# Functional mapping of noncoding regulatory variants prioritizes candidate genes associated with chronic obstructive pulmonary disease

**DOI:** 10.64898/2026.12.17.773522

**Authors:** Yefan Wang, Zhiyu Zhang, Zihang Yin, Zihan Li, Guanjie Zheng, Wuming Wang, Ya Guo, Wenchao Gu

**Affiliations:** Department of Pulmonary and Critical Care Medicine, Shanghai Pudong New Area People’s Hospital, Shanghai Jiao Tong University School of Medicine (SJTUSM), Shanghai 200001, China; Key Laboratory for the Genetics of Developmental and Neuropsychiatric Disorders (Ministry of Education), Joint International Research Laboratory of Metabolic and Developmental Sciences, School of Life Sciences and Biotechnology, Shanghai Jiao Tong University, Shanghai 200240, China; John Hopcroft Center for Computer Science, Shanghai Jiao Tong University, Shanghai 200240, China; School of Biomedical Sciences, Faculty of Medicine, The Chinese University of Hong Kong, Hong Kong, China

**Keywords:** Chronic obstructive pulmonary disease, Functional genomics, Gene regulation, Massively parallel reporter assays, Noncoding variants

## Abstract

Chronic obstructive pulmonary disease (COPD) is a leading cause of morbidity and mortality worldwide, accounting for approximately 3.4 million deaths in 2023. Although numerous COPD-associated variants have been identified, their functional consequences remain incompletely characterized, particularly for those within enhancers and promoters, limiting their potential utility in disease prevention and management. Here, using massively parallel reporter assays (MPRA), we identified 310 significant enhancer variants and 53 significant promoter variants associated with 50 protein-coding genes. Enhancer variants preferentially altered motifs associated with AP-1/ATF, ETS, GLIS2, and TEAD factors, potentially affecting signaling-responsive transcriptional programs. In contrast, promoter variants significantly affected GC-rich motifs, with some disrupting core promoter elements, including the initiator (Inr). Furthermore, multi-omics analyses prioritized putative target genes for enhancer variants, and CRISPRi-mediated repression of an endogenous enhancer significantly reduced *NTN4* expression, supporting its regulatory function. Notably, 37 of the 50 promoter-associated genes (74%) were not linked to enhancer-associated variants, underscoring the complementary value of promoter variant screening. These genes were enriched in biological processes related to stimulus responses, signaling, and cell communication (27 genes, 54%), as well as clinically relevant traits involving respiratory disease biomarkers and pulmonary function (20 genes, 40%). Furthermore, 13 genes (26%) were differentially expressed in inflamed cell states derived from COPD patients. Together, these findings reveal distinct yet complementary regulatory architectures, through which enhancer and promoter variants may influence different sets of genes and contribute to inter-individual variation in COPD susceptibility. This study provides an MPRA-based framework for functionally interpreting noncoding genetic variation in complex diseases.

## Introduction

Chronic obstructive pulmonary disease (COPD) represents a major and growing global health challenge, contributing substantially to morbidity, disability, and mortality.^1–3^ In 2023, COPD ranked as the seventh leading cause of disability-adjusted life years (DALYs) worldwide and the third leading cause of death, accounting for approximately 3.4 million deaths globally.^4–6^ The global healthcare and socioeconomic burden of COPD is projected to increase further over the coming decades, particularly in the context of population aging.^5,7^ COPD is a common, heterogeneous, and progressive lung disease characterized by persistent airflow limitation and chronic respiratory symptoms, including dyspnea, cough, and sputum production.^1,8^ Because symptoms often develop insidiously and may remain unrecognized for years, COPD is frequently diagnosed at an advanced stage, when substantial and potentially irreversible structural and functional lung damage may have already developed.^9,10^ COPD has a multifactorial etiology, with abnormal lung development, cigarette smoking, air pollution, and occupational exposures representing major risk factors.^2,11,12^ Importantly, individuals with comparable environmental exposures can exhibit markedly different risks of developing COPD, highlighting the substantial contribution of genetic factors to disease susceptibility.^13–15^ Therefore, systematically identifying genetic determinants of COPD susceptibility is essential for improving early risk assessment, informing targeted prevention strategies, and ultimately reducing the health and economic burden of COPD.

Genome-wide association studies (GWAS) and whole-genome sequencing (WGS) studies have identified numerous genetic loci and variants associated with COPD susceptibility and lung function, providing important insights into the genetic architecture of the disease.^16–32^ Nevertheless, because most disease-associated variants lie in noncoding regions of the genome and their functional consequences remain incompletely characterized,^32–34^ linking these genetic associations to candidate genes and elucidating their roles in COPD pathogenesis remain challenging.

Massively parallel reporter assays (MPRA) enable high-throughput quantitative assessment of the regulatory activities of thousands of candidate sequences and identification of genetic variants that alter transcriptional activity through allele-specific comparisons. Previous studies have applied MPRA to characterize COPD-associated enhancer variants, initially focusing on individual GWAS loci such as *FAM13A* and subsequently expanding to multiple disease-associated loci.^35,36^ Despite these advances, the functional characterization of COPD-related candidate noncoding variants remains incomplete. In particular, genome-wide functional screening of COPD-related candidate enhancer variants remains limited, while the regulatory effects of promoter variants have received comparatively little attention.

To address this knowledge gap, we aimed to systematically characterize COPD-associated candidate variants in enhancers and promoters using MPRA and identify candidate genes whose altered expression may contribute to COPD susceptibility. We first designed 300-bp oligonucleotides comprising 263-bp genomic sequences flanked by 37-bp adapter sequences to preserve the regulatory sequence grammar surrounding candidate variants as much as possible. We then evaluated allele-specific reporter activities of candidate variants in two lung-derived cell models, enabling the identification of functional variants across distinct cellular contexts. We next assessed variant-associated changes in predicted transcription factor-binding motifs and integrated complementary genomic evidence to prioritize potential target genes. Selected enhancer–gene regulatory relationships were further examined using CRISPR interference (CRISPRi). In addition, we performed functional enrichment and gene expression analyses to characterize the biological functions and disease relevance of genes associated with promoter variants. Together, our findings provide a functional resource for interpreting COPD-associated noncoding genetic variation and reveal distinct yet complementary regulatory features of enhancer and promoter variants in a complex human disease context. Furthermore, we prioritized candidate genes that may contribute to COPD pathogenesis, providing a foundation for future mechanistic investigations.

## Materials and Methods

### Candidate variant selection and MPRA design

COPD-related candidate variants were compiled from the NHGRI–EBI GWAS Catalog and published genome-wide association and whole-genome sequencing studies.^16–32^ Additional variants in strong linkage disequilibrium (LD; *r*^2^ > 0.8) within ±500 kb of each reported variant were identified using PLINK and 1000 Genomes Project genotypes.^37^ ATAC-seq peaks were merged across human lung tissues and cell lines, as were H3K27ac ChIP-seq peaks. Only variants overlapping both peak sets were retained. For MPRA, a 263-bp genomic sequence was designed for each reference (REF) and alternative (ALT) allele of 1,900 enhancer and 330 promoter variants. Both libraries included positive and negative controls.

### MPRA experiments and data analysis

Enhancer sequences were inserted downstream of a reporter under the control of the plasmid’s basal transcriptional start element, whereas promoter sequences directly drove reporter transcription. Both plasmid libraries were transfected into A549 and IMR-90 cells in three biological replicates. In A549 cells, promoter activities were also assayed in the presence of a downstream cytomegalovirus (CMV) enhancer.

Only variants with both REF and ALT alleles detected in all three replicates were retained. RNA and plasmid DNA barcode counts were normalized to reads per million (RPM), and MPRA activity was calculated as log_2_(RPM_RNA_/RPM_DNA_). To identify sequences with reporter activity, we used limma’s treat function to test whether mean adjusted activity exceeded a threshold defined using one median absolute deviation of negative-control activities. Allelic effects (ALT − REF) were estimated using linear models accounting for variation among biological replicates and assessed using empirical Bayes-moderated *t*-tests in limma. For both analyses, significance was defined as a Benjamini–Hochberg false discovery rate (FDR) < 0.05. MPRA-significant REF–ALT pairs were defined as those meeting all three criteria: an allelic FDR < 0.05, an absolute difference in mean log_2_ activity of at least log_2_(1.25), and at least one active allele. Further details of the experimental and analytical procedures are provided in the Supplementary Materials.

### CRISPRi and RT-qPCR

CRISPR interference (CRISPRi) was used to repress the endogenous enhancers containing rs17368365 and rs11714052 in A549 cells. For each enhancer, two independent single-guide RNAs (sgRNAs) were designed to target sequences surrounding the corresponding variant. An sgRNA targeting the AAVS1 safe-harbor locus served as the control. Following CRISPRi targeting of the enhancers containing rs17368365 and rs11714052, the expression levels of *NTN4* and *SNRPF*, and of *GATA2* and *EEFSEC*, respectively, were measured by RT-qPCR. Each condition was assessed in nine biological replicates (*n* = 9), with qPCR performed in technical triplicate. Relative gene expression was quantified using the 2^−ΔΔ*Ct*^ method with *GAPDH* as the reference gene. Groups were compared using two-sided Welch’s *t* tests on ΔCt values. Primers used in this study were provided in Table S1.

### Bioinformatic and statistical analyses

Allelic differences in transcription factor (TF) motif scores were quantified using motifbreakR and HOCOMOCO v14 CORE motifs.^38,39^ One-sided Fisher’s exact tests assessed enrichment of strong motif alterations in MPRA-significant versus non-significant variants. Pearson correlation coefficients were calculated between allelic changes in motif scores and MPRA allelic effects. For 98 signal-responsive TFs, the proportions of variants with motif alterations were compared using two-sided Fisher’s exact tests. Differences in motif GC content were assessed using two-sided Wald tests based on the Mann-Whitney effect, with standard errors adjusted for clustering by variant.

For lung single-nucleus RNA-sequencing data (GSE310058),^15^ gene expression was compared within samples between each of eight inflamed states and its lineage-matched reference. Paired bootstrap *t* tests used a minimum effect threshold of 0.1 on the log_2_(1 + mean normalized expression) scale. Benjamini–Hochberg correction was applied across gene-state comparisons (FDR < 0.05). Further details of the analytical procedures are provided in the Supplementary Materials.

## Results

### MPRA identification of functional enhancer and promoter variants

To systematically identify COPD-related candidate genetic variants, we compiled variants from the NHGRI–EBI GWAS Catalog and published GWAS and whole-genome sequencing studies,^16–32^ and expanded this set to include variants in strong linkage disequilibrium (Fig. 1A). After separately merging ATAC-seq and H3K27ac ChIP-seq peaks across lung tissues and cell lines (Table S2), we retained variants that overlapped both resulting peak sets, yielding 1,900 candidate enhancer variants and 330 candidate promoter variants (Fig. S1A and Table S3). The 263-bp genomic sequences corresponding to these variants, together with 37-bp adapter sequences (Table S4), were synthesized in parallel, followed by the incorporation of random 16-bp barcodes during library construction (Fig. 1B). To accurately assess enhancer and promoter activities, we employed a previously published and widely used reporter system.^40–42^ In this system, enhancer activity was measured by its ability to stimulate transcription from the plasmid’s basal transcriptional start element, whereas promoter activity was measured by the transcription driven directly by the inserted promoter sequences (Fig. 1C).

**Fig. 1.**
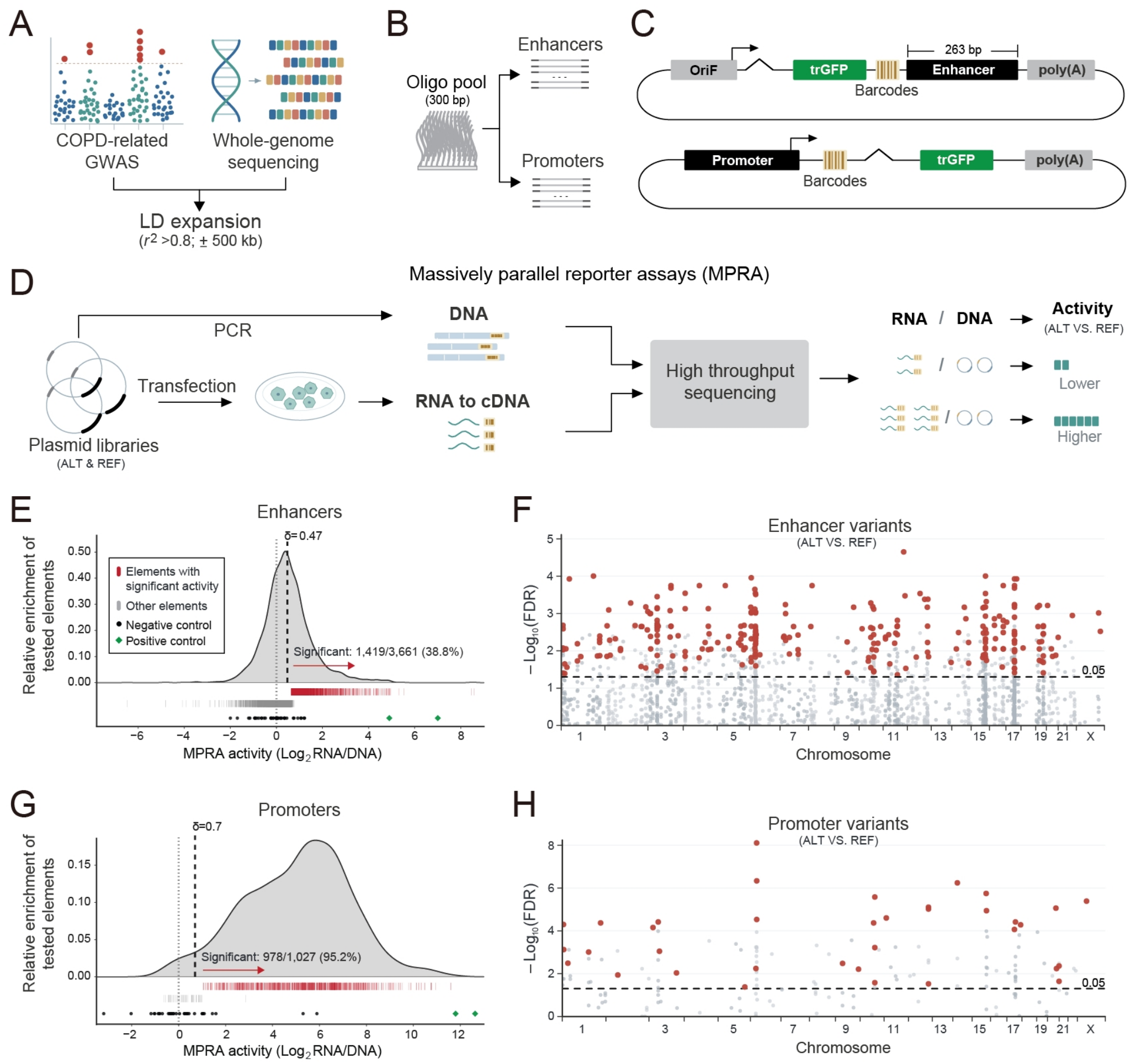
MPRA identification of functional enhancer and promoter variants. **A** Candidate variants related to COPD, identified through genome-wide association studies and whole-genome sequencing, underwent linkage disequilibrium expansion (*r*^2^ > 0.8; ±500 kb). **B** Synthesis of 300-bp REF/ALT oligonucleotides with 263-bp genomic inserts and 37-bp adapters. REF, reference allele; ALT, alternative allele. **C** Schematic of the MPRA plasmid constructs for enhancer (top) and promoter (bottom) assays. **D** MPRA workflow. Reporter libraries were transfected into A549 or IMR-90 cells in three biological replicates, and reporter activity was quantified by sequencing barcodes in RNA-derived cDNA and plasmid DNA. **E, G** Distributions of mean MPRA activity (log_2_(RNA/DNA)) for each candidate enhancer (**E**) or promoter (**G**) sequence in A549 cells. MPRA activity values were adjusted by subtracting the median activity of negative controls within each biological replicate. Red rugs indicate significantly active elements, whereas gray rugs indicate elements that did not meet the significance criteria. Black dots and green diamonds denote negative and positive controls, respectively. Dotted vertical lines indicate the median MPRA activity of the negative controls, and bold dashed vertical lines indicate the minimum activity thresholds, each defined as the median absolute deviation (MAD) of the negative-control activities (δ = 0.47 for enhancer and 0.70 for promoter). **F, H** Manhattan plots showing MPRA significance for REF–ALT pairs in enhancer regions (**F**) and promoter regions of protein-coding genes (**H**) in A549 cells. Red points denote MPRA-significant pairs, whereas gray points indicate pairs that did not meet the significance criteria. Horizontal dashed lines indicate the threshold (FDR = 0.05).

The enhancer and promoter plasmid libraries were each transfected into A549 and IMR-90 cells in three biological replicates, and oligo activity was quantified using normalized RNA-to-DNA barcode read-count ratios (Fig. 1D). Each tested sequence was required to be detected across all three biological replicates, and both alleles (ALT and REF) of each variant had to be detected for inclusion in downstream analyses. Across the four experimental groups, 97.3–98.7% of designed oligos passed these quality-control criteria. Furthermore, multiple unique barcodes were detected for each oligo in both the plasmid and corresponding cDNA libraries. The enhancer plasmid libraries contained a median of 32 unique barcodes per oligo, with corresponding cDNA libraries showing median values of 32 and 29 in A549 and IMR-90 cells, respectively. For the promoter libraries, the median number of unique barcodes was 195 in plasmid DNA and 183 and 181.5 in cDNA from A549 and IMR-90 cells, respectively (Fig. S1B–D). Additionally, consistent with expectations, the negative control sequences exhibited low MPRA activity, whereas the positive control sequences showed substantially higher MPRA activity (Fig. 1E). Importantly, MPRA activities were highly correlated across biological replicates in both enhancer (Pearson’s *r* = 0.910–0.982) and promoter (*r* = 0.989–0.998) assays (Fig. S2). These results demonstrate the reproducibility of the MPRA measurements and provide a reliable basis for subsequent analyses of allele-specific regulatory effects.

To identify active enhancer elements, we corrected for background by subtracting the median negative-control activity within each biological replicate. In A549 and IMR-90 cells, 1,419/3,661 (38.8%) and 1,328/3,612 (36.8%) candidate enhancers, respectively, were classified as active (indicated in red; Fig. 1E; Fig. S3A). Enhancer variants with at least one active REF or ALT sequence were retained for downstream analyses.

To identify functional enhancer variants, we next compared the MPRA activities of REF and ALT sequences for each variant using a linear model (limma empirical Bayes-moderated *t*-test, BH correction). REF–ALT pairs were classified as MPRA-significant if they met the three criteria: FDR < 0.05, an absolute difference in mean log_2_ activity of at least log_2_(1.25), and at least one allelic sequence classified as active. Across A549 and IMR-90 cells, we identified a total of 310 significant enhancer variants (indicated in red; Fig. 1F; Fig. S3B; Table S5).

We used the same approach to identify transcriptionally active promoters. 95.2% and 89.3% of the tested promoters, all of which contained annotated transcription start sites (TSSs), were identified as active in A549 and IMR-90 cells, respectively (978/1,027 and 917/1,027, respectively; Fig. 1G; Fig. S3C). We applied the same statistical methods and criteria to identify functional promoter variants. Across A549 and IMR-90 cells, we identified a total of 97 MPRA-significant promoter variants, including 42 located in the promoters of protein-coding genes (highlighted in red; Fig. 1H; Fig. S3D; Table S5).

Notably, over 89% of tested candidate promoters exhibited significant promoter activity in the respective cell types. In contrast, despite their ATAC-seq accessibility and H3K27ac enrichment, over 60% of candidate enhancer sequences showed no significant enhancer activity, consistent with previous studies reporting that many epigenetically defined candidate enhancers lack detectable activity in functional assays.^43,44^ To assess cell-type effects on enhancer activity, we compared MPRA activities between A549 and IMR-90 cells. The activities were strongly correlated (Pearson’s *r* = 0.80; Fig. S3E), with 27.1% of tested enhancer sequences exhibiting significant activity in both cell types. These results indicate substantial concordance in enhancer activity profiles between the two cell types despite their distinct cellular backgrounds.

### Functional enhancer variants preferentially affected transcription factor-associated motifs involved in signal-responsive regulation

To investigate the potential sequence mechanisms underlying the regulatory effects of MPRA-significant variants, we predicted allele-dependent changes in transcription factor (TF) motif scores using the motifbreakR package for enhancer and promoter variants separately (Table S6). Strikingly, compared with non-significant control variants, significant enhancer variants showed preferential enrichment for changes in motifs associated with signal-responsive regulatory elements. The most prominent enrichment was observed for AP-1/ATF-related motifs, including those recognized by JUN, JUNB, JUND, FOS, FOSB, FOSL1, FOSL2, BATF3, ATF3, and ATF7 (Fig. 2A). The ETS family represented another prominent group of enriched motifs, including ELK1, ELK3, ELK4, ETS1, ETS2, ETV1, ETV3, ETV5, and ELF2. Additional enriched motifs associated with signal-responsive regulation included those recognized by the members of TEAD family, TEAD2 and TEAD4, as well as GLIS2.

**Fig. 2.**
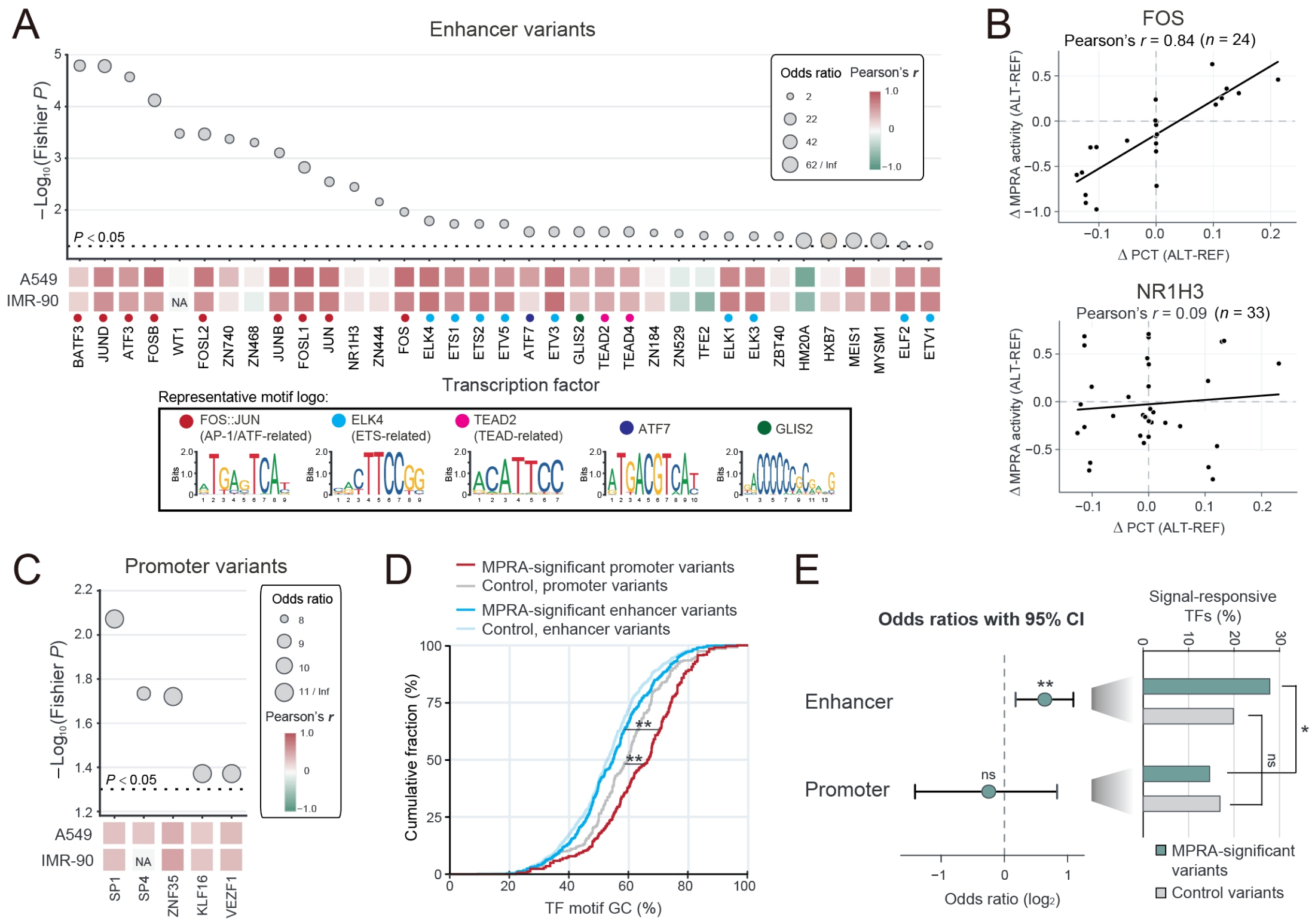
Functional enhancer variants preferentially affected transcription factor-associated motifs involved in signal-responsive regulation. **A, C** Enrichment of strong allelic TF motif alterations among MPRA-significant enhancer (**A**) and promoter (**C**) variants relative to control variants was assessed using one-sided Fisher’s exact tests. Bubbles show motifs with *P* < 0.05, with size indicating the odds ratio. For each TF in each cell type, heatmap colors represent Pearson correlations between normalized motif binding score changes (ΔPCT) and MPRA activity changes across all motif-matched variants. NA, fewer than five motif-matched variants or insufficient TF expression in the corresponding cell type. Representative motifs are shown in the bottom panel of Fig. 2A. **B** Correlations for FOS (top) and NR1H3 (bottom) in A549 enhancer assays. Solid lines indicate linear regression fits. **D** Cumulative distributions of TF motif GC content across variant–TF pairs with strong motif alterations, shown separately for MPRA-significant and control enhancer and promoter variants. Groups were compared using two-sided Wald tests. **E** Left: enrichment of strong signal-responsive TF motif alterations in MPRA-significant versus non-significant control variants, assessed separately for enhancers and promoters using two-sided Fisher’s exact tests. Filled circles and error bars represent odds ratios and their corresponding 95% confidence intervals. Right: proportions of variants with strong motif alterations for signal-responsive TFs. Enhancer and promoter proportions were compared separately using two-sided Fisher’s exact tests. \**P* < 0.05; \*\**P* < 0.01; ns, not significant.

To assess the relationship between the extent of motif changes and the magnitude of MPRA activity changes, we examined the correlation between normalized motif score changes (ΔPCT) and allelic differences in MPRA activity (heatmaps shown in Fig. 2A). Most AP-1/ATF- and ETS-related motifs showed strong positive correlations, exemplified by FOS (Pearson’s *r* = 0.84 in A549 and 0.70 in IMR-90 cells; Fig. 2A and B; Fig. S4A). TEAD-related motifs and the GLIS2 motif showed moderate correlations (Fig. S4B, C). By contrast, NR1H3 showed correlation coefficients close to zero (Fig. 2B; Fig. S4D). These relationships between motif alterations and functional effects provided further support for AP-1/ATF, ETS, GLIS2, and TEAD as potential regulatory mediators. The corresponding TFs include MAPK-responsive members of the AP-1/ATF and ETS families,^45–47^ TEAD factors that mediate YAP-dependent transcription downstream of Hippo signaling,^48^ and GLIS2, which has been implicated in Hedgehog pathway regulation.^49^ Given the roles of these factors and pathways in lung inflammation,^50,51^ cellular stress responses,^47^ and tissue regeneration,^51,52^ alterations in these motifs may influence the corresponding transcriptional programs.

In contrast to enhancer variants, functional promoter variants exhibited a distinct motif profile, with enrichment primarily involving motifs recognized by SP1, SP4, KLF16, ZNF35, and VEZF1 (Fig. 2C). Notably, four of these five motifs were characterized by high GC content. Consistent with this observation, TF motifs affected by MPRA-significant promoter variants had significantly higher mean GC content than those affected by control promoter variants (*P* = 0.006) or MPRA-significant enhancer variants (*P* = 2.03 × 10⁻⁷; Fig. 2D). Together, these results indicate a preferential association of MPRA-significant promoter variants with GC-rich TF-associated motifs.

To further assess the relationship between enhancer variants and signal-responsive transcriptional regulation, we curated a set of 98 signal-responsive TFs from databases (Table S7), and compared the proportions of variants with strong predicted alterations in motifs for these TFs. This proportion was higher among MPRA-significant enhancer variants than among non-significant control variants (*P* < 0.01), whereas the corresponding comparison for promoter variants was not significant (*P* = 0.725). Among MPRA-significant variants, enhancer variants were also more likely than promoter variants to show these motif alterations (*P* < 0.05), whereas the proportions did not differ significantly between enhancer and promoter controls (*P* = 0.347, Fig. 2E). These results suggest that enhancer variants may influence transcriptional programs involved in inflammation, cellular stress responses, and tissue regeneration by perturbing recognition sequences for signal-responsive TFs. Together with the preferential effects of MPRA-significant promoter variants on GC-rich motifs (Fig. 2D), these findings support distinct transcriptional regulatory features of the two variant classes.

### Functional enhancer variants were linked to candidate target genes

To identify genes potentially regulated by functional enhancer variants, we integrated lung eQTL and meQTL data with ABC predictions and Hi-C chromatin interaction information from lung tissues and relevant cell lines (Fig. 3A). For additional reference, we also provided genes located within the contact domains containing the enhancer variants. The detailed results are provided in Table S8. To assess the disease relevance of the prioritized target genes, we selected the top 100 enhancer variants ranked by absolute allelic effect after excluding variants in the major histocompatibility complex (MHC) region. These variants were linked to 171 candidate target genes. Disease-gene association enrichment analysis using STRING DISEASES identified COPD as one of the most significantly enriched disease terms among these genes (Fig. 3B). Notably, genes associated with the COPD term included *FAM13A*, a well-established COPD susceptibility gene whose genomic locus has been repeatedly implicated in COPD genetic association studies.^16,53–55^ In our analysis, the enhancer-associated variant rs2904259 was linked to *FAM13A* and exhibited significant allelic effects in both A549 and IMR-90 cells, with the C allele reducing enhancer activity relative to the T allele (A549: Δlog_2_ = –1.10, FDR = 1.80 × 10^−4^; IMR-90: Δlog_2_ = –2.81, FDR = 1.42 × 10^−3^). The motifbreakR analysis predicted that the C allele of rs2904259 reduces the motif match score for FOS:JUN (Fig. 3C). Functional studies have revealed that *Fam13a* deficiency attenuates chronic cigarette smoke-induced emphysema in mice.^54^ Furthermore, a previous study used base editing to convert the T allele of rs2904259 to C in H1299 cells, resulting in a significant reduction in *FAM13A* expression.^56^ Thus, our MPRA screening identified rs2904259 as a functionally relevant FAM13A-linked variant, consistent with independent endogenous base-editing evidence demonstrating its regulatory effect on *FAM13A* expression.

**Fig. 3.**
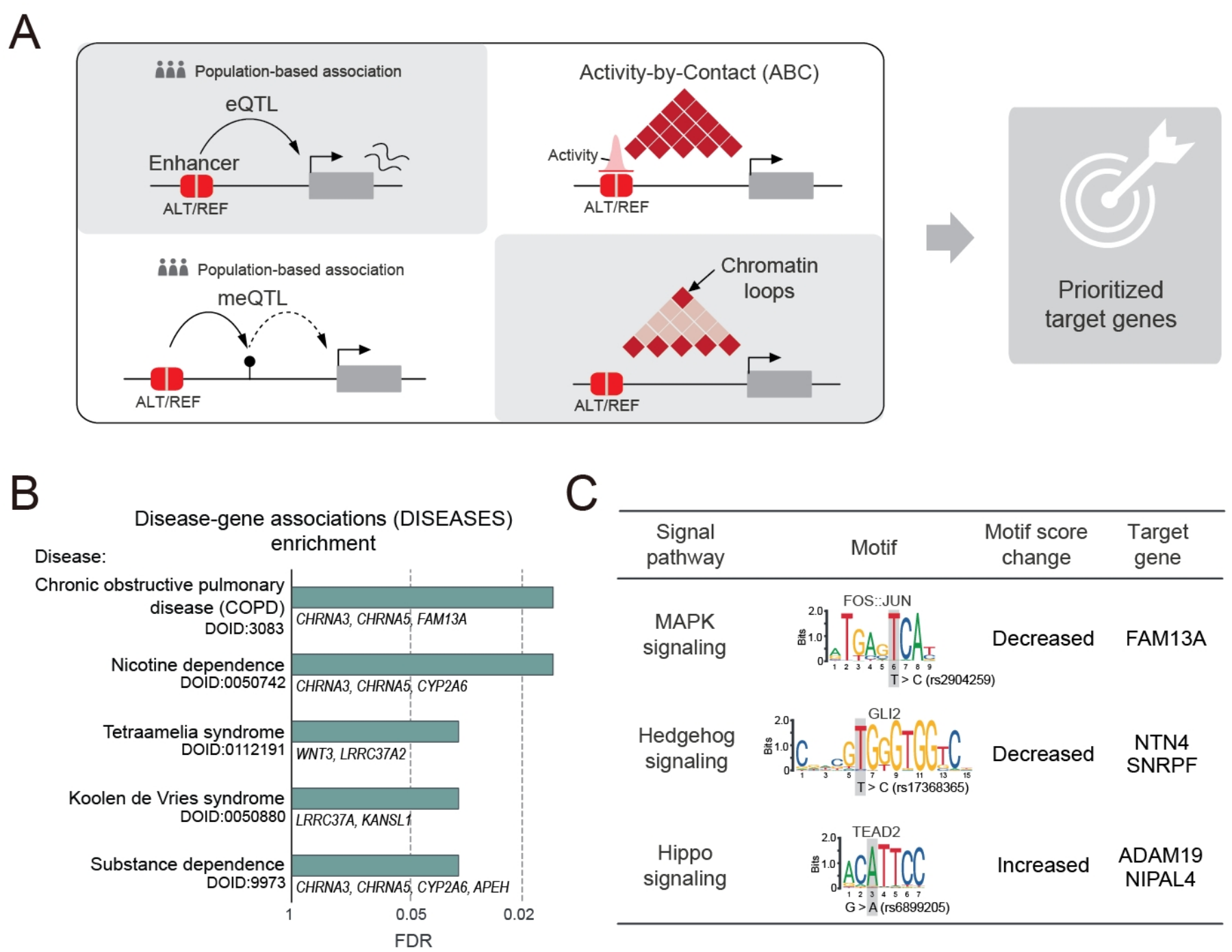
Functional enhancer variants were linked to candidate target genes. **A** Schematic of four approaches for linking enhancer variants to candidate target genes: expression quantitative trait loci (eQTL), DNA methylation quantitative trait loci (meQTL), activity-by-contact (ABC) predictions, and Hi-C chromatin loops. **B** Results of disease-gene association enrichment (DISEASES) analysis. Bar plots show false discovery rates (FDRs), with the corresponding genes listed below each bar. **C** Representative enhancer variants and their affected TF-binding motifs, together with associated signaling pathways and prioritized target genes.

Notably, in addition to affecting motifs associated with FOS:JUN and MAPK-responsive elements, enhancer variants may also influence target gene expression through alterations in motifs associated with other signal-responsive regulatory pathways, including Hedgehog and Hippo signaling (Fig. 2A). For example, the T-to-C substitution at rs17368365 significantly reduced enhancer activity (A549: Δlog_2_ = –0.73, FDR = 4.17 × 10^−4^; IMR-90: Δlog_2_ = –0.78, FDR = 8.76 × 10^−3^). Motif analysis predicted that the C allele reduces the motif score for the Hedgehog-associated TF GLI2 (Fig. 3C). Candidate target genes for this variant included *NTN4* and *SNRPF*, with lung eQTL data showing that the C allele was associated with lower *NTN4* expression (slope = –0.152, *P* = 3.92 × 10^−5^), consistent in direction with the MPRA effect. *NTN4* encodes netrin-4, an extracellular matrix protein that contributes to basement membrane organization, and has been implicated as a candidate effector gene at a COPD susceptibility locus in previous genetic studies.^57,58^ Additionally, the G-to-A substitution at rs6899205, which was predicted to strengthen a motif recognized by the Hippo-associated transcription factor TEAD2, significantly increased enhancer activity (Fig. 3C). This variant was linked to *ADAM19*, a gene previously implicated in lung function and COPD susceptibility.^59–61^ Consistent with the MPRA results, lung eQTL data showed that the A allele of rs6899205 was associated with increased *ADAM19* expression (slope = 0.157, *P* = 2.09 × 10^−11^).

### CRISPRi targeting endogenous enhancers significantly reduced *NTN4* expression

We next performed CRISPRi experiments to validate the regulatory relationships suggested by target gene mapping in endogenous contexts. At the *NTN4* locus, A549 chromatin profiles showed ATAC-seq and H3K27ac ChIP-seq signals at the promoter and three candidate enhancer regions, including the region containing rs17368365 (enhancer #1; Fig. 4A). CTCF-based chromatin interactions were primarily detected between a site co-occupied by CTCF and the cohesin subunit RAD21 upstream of enhancer #1 and the *NTN4* promoter, whereas RNA polymerase II subunit A (POLR2A)-based interactions were predominantly observed between enhancer #1 and the *NTN4* promoter. These patterns suggest that the upstream CTCF/RAD21 co-occupied site may contribute to organizing the local chromatin interaction landscape, potentially acting as a boundary that helps define the interaction domain encompassing the *NTN4* promoter.^62–65^ In contrast, POLR2A-associated interactions provide additional evidence supporting a preferential chromatin connection between enhancer #1 and the *NTN4* promoter. Additionally, the C allele is relatively infrequent, with an allele frequency of 8%, compared with 92% for the T allele in the 1000 Genomes Project (Fig. 4B, top panel). In MPRA, both the T- and C-containing sequences showed enhancer activity significantly above the negative-control background in A549 and IMR-90 cells (Table S5). In A549 cells, the C allele showed significantly lower enhancer activity than the T allele (Fig. 4B, bottom panel).

**Fig. 4.**
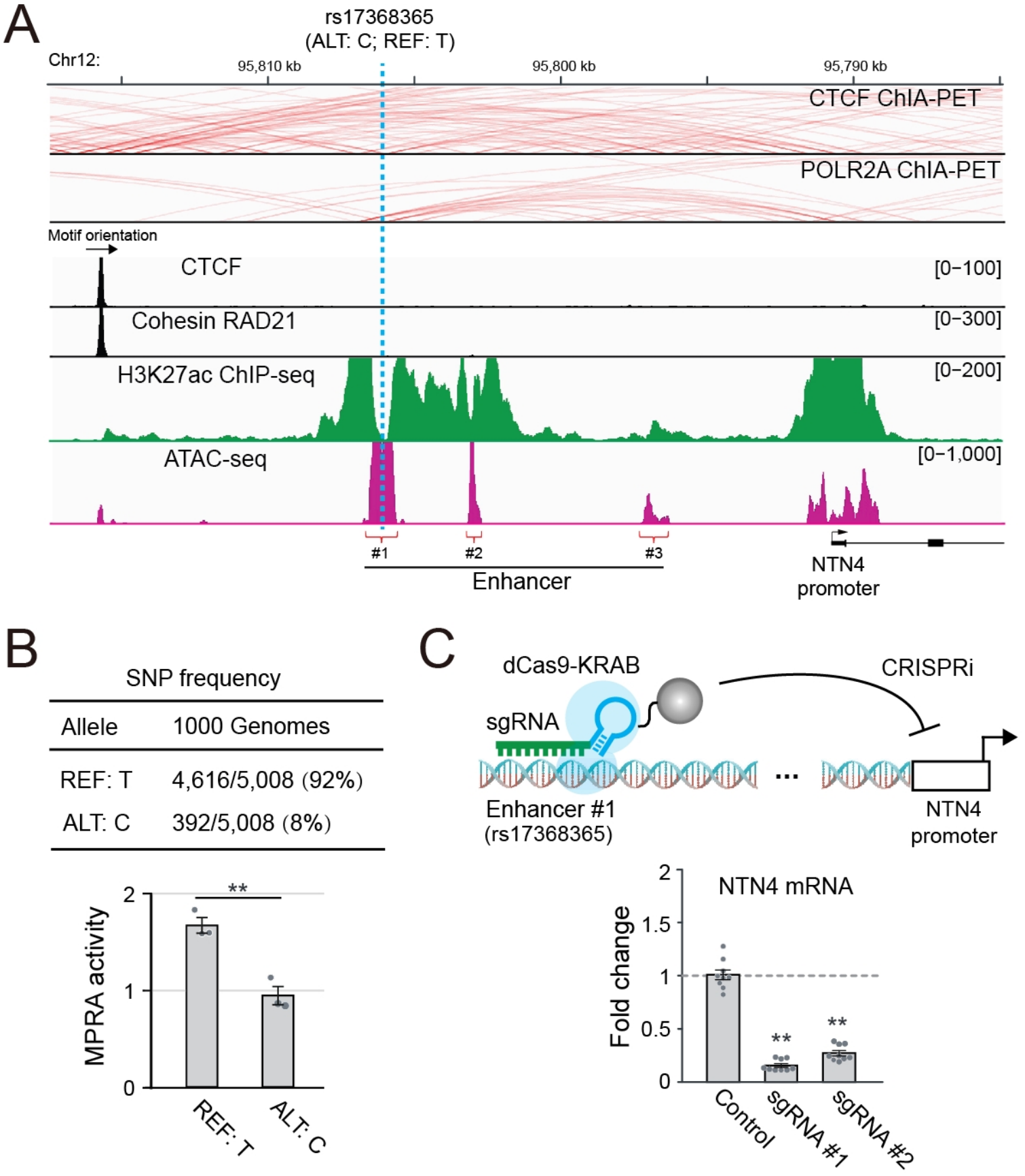
CRISPRi targeting endogenous enhancers significantly reduced *NTN4* expression. **A** CTCF, cohesin subunit RAD21, ATAC-seq, and H3K27ac ChIP-seq signals at the NTN4 promoter and the rs17368365-containing enhancer region in A549 cells. CTCF- and POLR2A-mediated chromatin interactions detected by ChIA-PET are shown above the ChIP-seq signals. The dashed vertical line marks the variant position, and the horizontal arrow indicates the orientation of the CTCF motif, which has a measured CTCF-binding affinity score of 3.5.^80^ **B** Allele frequencies of rs17368365 in the 1000 Genomes Project (top). MPRA activities of the REF (T) and ALT (C) alleles of rs17368365 in A549 cells, expressed as log_2_(RNA/DNA) (bottom). Bars show mean ± SEM. **Benjamini–Hochberg-adjusted *P* < 0.01 (limma empirical Bayes–moderated *t*-test). **C** CRISPRi targeting of the rs17368365-containing enhancer using specific sgRNAs (top) and RT-qPCR analysis of *NTN4* expression in A549 cells (bottom). Each point represents one biological replicate, with *NTN4* expression normalized to *GAPDH.* An sgRNA targeting the AAVS1 locus was used as a control (*n* = 9). *P* values were obtained using two-sided unpaired Welch’s *t*-tests based on ΔCt values. Bars show mean ± SEM. \*\**P* < 0.01.

To ensure the robustness of the CRISPRi experiments, we designed two independent sgRNAs targeting distinct sites within rs17368365 enhancer #1 (Fig. S5A). Each sgRNA was individually cloned into a plasmid expressing dCas9-KRAB, and the resulting constructs were verified by Sanger sequencing. The corresponding lentiviruses were then generated and used to transduce A549 cells. Following puromycin selection to establish stable expression of dCas9-KRAB and the respective sgRNAs, target gene expression was assessed by RT-qPCR. Each condition was evaluated using nine biological replicates (*n* = 9), with GAPDH used for normalization. An sgRNA targeting the AAVS1 safe-harbor locus was used as a control. RT-qPCR analysis showed that both sgRNAs targeting enhancer #1 significantly reduced *NTN4* expression, with mean expression levels decreasing by 84.6% and 73.1%, respectively, relative to the AAVS1 control (Fig. 4C). In contrast, expression of *SNRPF*, another identified candidate target gene associated with rs17368365, was not significantly affected (Fig. S5B). These findings support a role for the rs17368365-containing enhancer in regulating endogenous *NTN4* expression.

Notably, GATA2 deficiency has been associated with pulmonary manifestations relevant to COPD pathophysiology, including subpleural and paraseptal emphysema, as well as pulmonary arterial hypertension (PAH).^66^ These clinical observations support the potential relevance of GATA2 to pulmonary homeostasis and disease-associated processes. In our study, the functional variant rs11714052 was located within the same contact domain as *GATA2*, suggesting a potential regulatory link between the rs11714052-containing enhancer and *GATA2*. Our MPRA results showed that the A allele of rs11714052 significantly reduced enhancer activity compared with the G allele in A549 cells.

To further investigate whether this enhancer regulates nearby gene expression, we performed CRISPRi-mediated enhancer repression. Two independent sgRNAs targeting this enhancer significantly reduced mean *GATA2* expression by 32.5% and 17.4%, respectively, whereas the expression of the more proximally located gene, *EEFSEC*, was not significantly affected (Fig. S5C–H).

### Complementary identification of functional promoter variants

It has been shown that some human promoters with low intrinsic activity respond strongly to enhancers.^41^ To determine whether additional COPD-associated variants showed allelic effects in this context, we incorporated the cytomegalovirus (CMV) enhancer, a well-established regulatory element in reporter assays, downstream of the promoter-driven reporter cassette (Fig. 5A). We performed MPRA using the same experimental strategy as that used for assays without a CMV enhancer. The resulting data were of high quality, comparable to that of the original promoter MPRA, as reflected by the median numbers of unique barcodes per oligo (295 in plasmid DNA libraries and 286 in cDNA libraries) and strong correlations in MPRA activities across biological replicates (Pearson’s *r* = 0.9972–0.9989) (Fig. S6A–D). Among the 1,003 promoter oligos tested, 938 (93.5%) were classified as active promoters, and a total of 63 significant promoter variants were identified. Although the allelic effects (ALT – REF) measured in A549 cells with and without a CMV enhancer were strongly correlated (Pearson’s *r* = 0.80), the CMV enhancer-containing assay identified 23 additional promoter variants associated with 12 protein-coding genes and five non-coding genes (Fig. 5B; Fig. S6E, F). These results demonstrate that incorporating a CMV enhancer provides a complementary strategy for identifying functional promoter variants. Collectively, the three assay conditions (A549 without a CMV enhancer, A549 with a CMV enhancer, and IMR-90 without a CMV enhancer) identified 120 significant promoter variants associated with 50 protein-coding genes and 49 non-protein-coding genes (Table 1; Table S9).

**Fig. 5.**
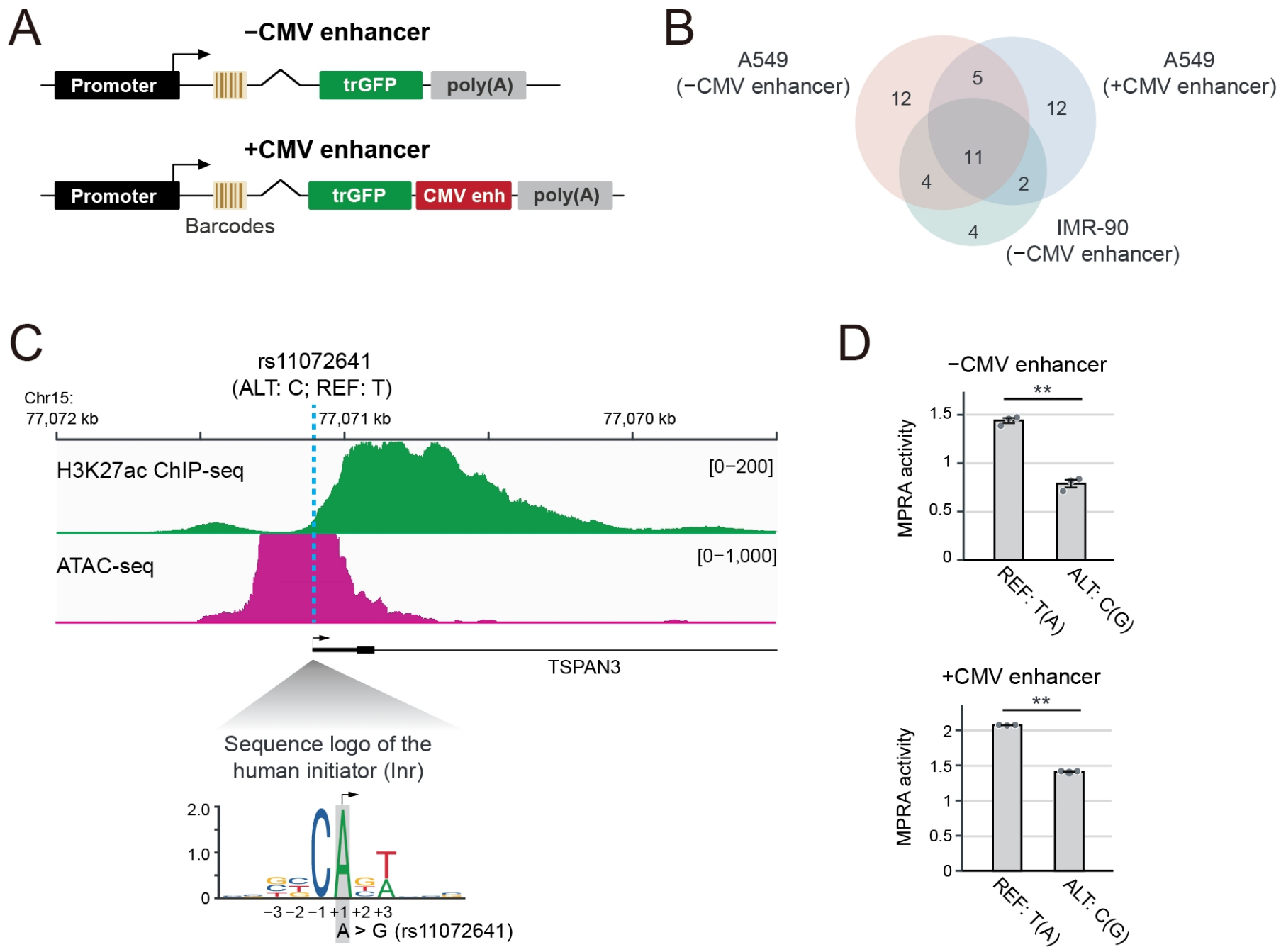
Complementary identification of functional promoter variants. **A** Schematic representation of the promoter MPRA construct containing a CMV enhancer. **B** Venn diagram showing the overlap of protein-coding genes associated with MPRA-significant promoter variants across three conditions: A549 without a CMV enhancer, A549 with a CMV enhancer, and IMR-90 without a CMV enhancer. **C** ATAC-seq and H3K27ac ChIP-seq signals at the *TSPAN3* promoter region in A549 cells, together with the human initiator motif. The dashed vertical line indicates the position of rs11072641, with the corresponding nucleotide substitution shown below the Inr motif. **D** MPRA activities of the REF (T) and ALT (C) alleles of rs11072641 in A549 cells without (top) or with (bottom) a CMV enhancer, expressed as log_2_(RNA/DNA). Bars show mean ± SEM. ** Benjamini–Hochberg-adjusted *P* < 0.01 (limma empirical Bayes–moderated *t*-test).

**Table 1.** Distribution of promoter variant-associated protein-coding genes across enriched GO biological processes and human phenotype terms.

| **Gene symbol** | **Variant** | **GO biological process terms** |  |  | **Monarch human phenotype terms** |  |  |
|  |  | Regulation of response to stimulus | Regulation of cell communication | Regulation of signaling | Respiratory disease biomarker | FEV<sub>1</sub>/FVC ratio | Pulmonary function measurement |
|---|---|---|---|---|---|---|---|
| ***AFAP1L1*** | rs62378114 |  |  |  | ✓ | ✓ | ✓ |
| *APIP* | rs2956110 | ✓ | ✓ | ✓ |  |  |  |
| ***ARFGEF2*** | rs2273101 | ✓ | ✓ | ✓ |  |  |  |
| ***ARHGEF26*** | rs1713828 |  |  |  | ✓ | ✓ | ✓ |
| ***ARHGEF3*** | rs561078856 | ✓ | ✓ | ✓ |  |  |  |
| ***ATF6B*** | rs3130288 | ✓ | ✓ | ✓ |  |  |  |
| ***CCNL1*** | rs35295311 |  |  |  |  |  |  |
| ***CHRNA4*** | rs191789990; |  | ✓ | ✓ | ✓ |  |  |
| ***CSF3*** | rs2227322 | ✓ | ✓ | ✓ |  |  |  |
| ***CTDNEP1*** | rs139127661 | ✓ | ✓ | ✓ |  |  |  |
| ***DBNDD2*** | rs2743252 | ✓ | ✓ | ✓ |  |  |  |
| ***DENND5A*** | rs34494849 |  |  |  | ✓ | ✓ | ✓ |
| ***EFHB*** | rs63724960 | ✓ | ✓ | ✓ |  |  |  |
| ***ENSG00000257767*** | rs2074055 |  |  |  |  |  |  |
| ***FGFR1*** | rs4647906 | ✓ | ✓ | ✓ |  |  |  |
| ***FPR3*** | rs12609373 | ✓ |  |  |  |  |  |
| ***GADD45G*** | rs3138499 | ✓ | ✓ | ✓ |  |  |  |
| ***GNB1*** | rs6603805 |  |  |  |  |  |  |
| *GPX1* | rs1800668 |  |  |  |  |  |  |
| ***HCRTR1*** | rs12740754 | ✓ | ✓ | ✓ | ✓ | ✓ | ✓ |
| *HLA-DQA1* | rs9272420; |  |  |  | ✓ |  |  |
| *HLA-DQB1* | rs1029267040 | ✓ |  |  | ✓ | ✓ | ✓ |
| *HLA-DRB1* | rs17211105 | ✓ | ✓ | ✓ |  |  |  |
| ***HOOK2*** | rs76211352 |  |  |  | ✓ |  | ✓ |
| ***IKZF3*** | rs1453559 |  |  |  | ✓ |  |  |
| ***KLF16*** | rs571616389 |  |  |  | ✓ | ✓ | ✓ |
| ***KLHL21*** | rs78728410 |  |  |  |  |  |  |
| ***LLGL2*** | rs368354171 | ✓ | ✓ | ✓ | ✓ | ✓ | ✓ |
| ***LTBR*** | rs10849448 | ✓ | ✓ | ✓ |  |  |  |
| ***MAPKAPK5*** | rs151283114 | ✓ | ✓ | ✓ |  |  |  |
| *MAPT* | rs62056779 | ✓ | ✓ | ✓ |  |  | ✓ |
| ***MEAF6*** | rs140274410 | ✓ |  |  |  |  |  |
| ***MIGA2*** | rs10513506 |  |  |  |  |  |  |
| *MMP14* | rs1004030 | ✓ | ✓ | ✓ |  |  |  |
| *MORF4L1* | rs559356968 | ✓ |  |  |  |  |  |
| ***NRG1*** | rs7820838 | ✓ | ✓ | ✓ | ✓ | ✓ | ✓ |
| ***PARK7*** | rs35675666 | ✓ | ✓ | ✓ |  |  |  |
| *PDHX* | rs2956110 |  |  |  | ✓ | ✓ | ✓ |
| ***PLP2*** | rs41298450 |  |  |  |  |  |  |
| ***PSMA4*** | rs3813572 |  |  |  | ✓ | ✓ | ✓ |
| ***PUSL1*** | rs61766198 |  |  |  |  |  |  |
| ***SERTAD2*** | rs2302643 |  |  |  | ✓ | ✓ | ✓ |
| ***SHB*** | rs184884455 | ✓ |  |  | ✓ | ✓ | ✓ |
| *TGFB2* | rs112369231 | ✓ | ✓ | ✓ | ✓ | ✓ | ✓ |
| *TSPAN14* | rs116857892; | ✓ | ✓ | ✓ | ✓ |  | ✓ |
| *TSPAN3* | rs11072641 |  |  |  | ✓ | ✓ | ✓ |
| *UBA7* | rs56048115 |  |  |  |  |  |  |
| ***VPS45*** | rs2027349 |  |  |  |  |  |  |
| ***ZNF165*** | rs34237199 |  |  |  |  |  |  |
| ***ZSWIM8*** | rs12256103 |  |  |  |  |  |  |

*Notes: A check mark indicates that the gene was annotated to the corresponding enriched term. The same variant (rs2956110) was linked to two protein-coding genes. MPRA promoter activities measured in both the forward and reverse orientations showed significant differences between the two alleles. Boldface indicates genes nominated by promoter MPRA but not linked to any MPRA-significant enhancer variant by eQTLs, meQTLs, ABC predictions, Hi-C loops or Hi-C contact domains (Supplementary Table S8).*

Promoters are typically characterized by core promoter elements, such as the initiator (Inr) and TATA box, which are generally absent from typical enhancers. Although some identified promoter variants overlapped with these elements, functional COPD-associated promoter variants were not significantly enriched in core promoter elements. Nevertheless, individual variants affecting core promoter elements can have substantial effects on promoter activity. For example, rs11072641 is located in the *TSPAN3* promoter region, where the A-to-G substitution (corresponding to a T-to-C substitution on the reference genome) alters the highly conserved adenine at position +1 of the Inr motif (Fig. 5C). In A549 cells, the G allele significantly reduced promoter activity relative to the A allele both in the absence and presence of a CMV enhancer (–CMV enhancer: Δlog_2_ = –0.65, FDR = 1.79 × 10^−6^; +CMV enhancer: Δlog_2_ = – 0.66, FDR = 2.23 × 10^−9^; Fig. 5D).

### Promoter variant-associated genes were enriched in biological processes and COPD-relevant traits

To characterize the biological functions of genes associated with MPRA-significant promoter variants and explore their potential relevance to COPD, we performed Gene Ontology (GO) biological process and Human Phenotype Ontology (HPO) enrichment analyses using the 50 associated protein-coding genes as input (Table 1). GO biological process analysis revealed significant enrichment of regulation of response to stimulus (26 genes, FDR = 0.0059), regulation of signaling, and regulation of cell communication (22 genes each, FDR = 0.0497 for both terms; Fig. 6A). Furthermore, Monarch-based human phenotype enrichment analysis identified significant enrichment for respiratory disease biomarker (19 genes, FDR = 1.52 × 10^−7^), FEV_1_/FVC ratio (14 genes, FDR = 4.37 × 10^−6^), and pulmonary function measurement (17 genes, FDR = 1.06 × 10^−5^; Fig. 6B).

**Fig. 6.**
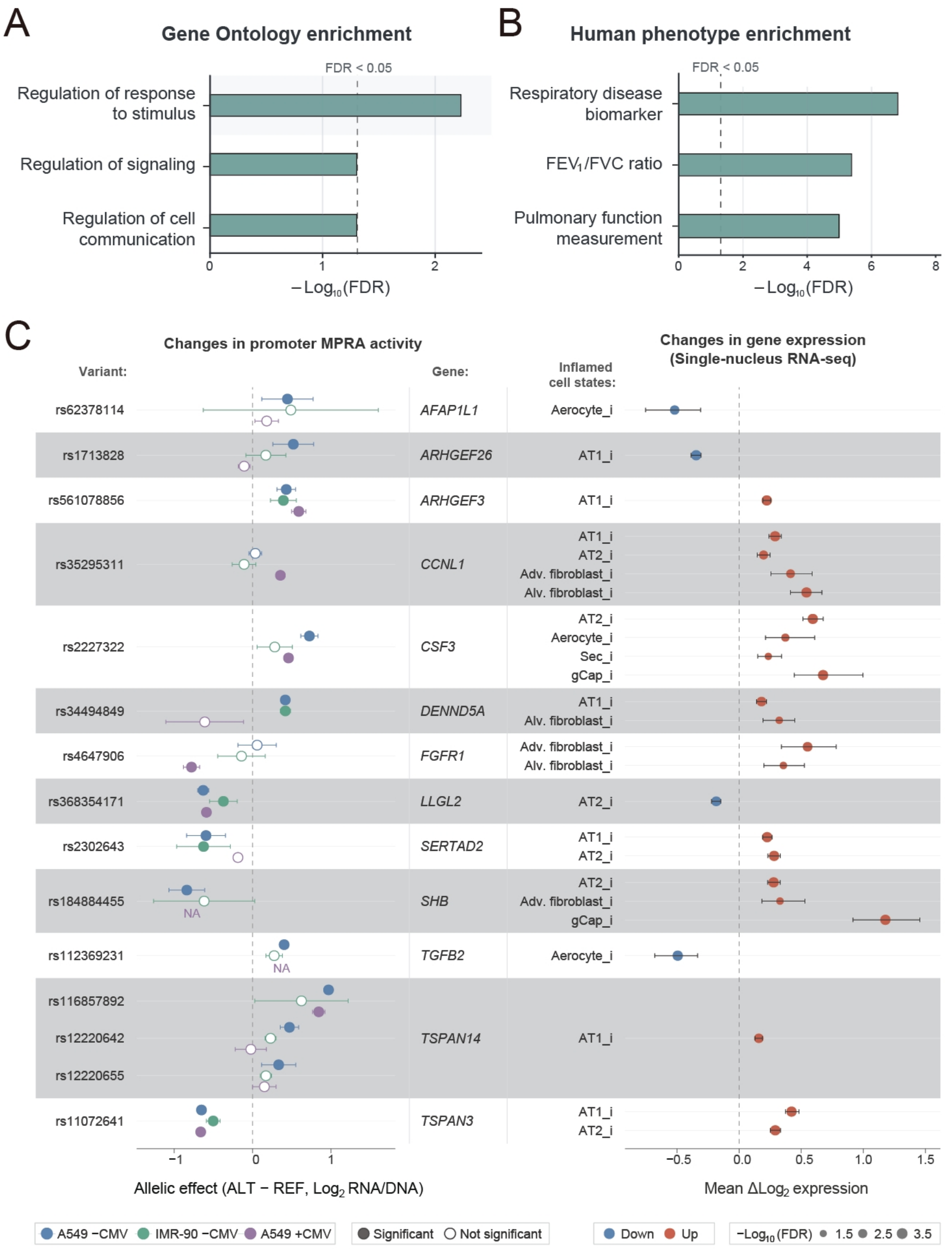
Promoter variant-associated genes were enriched in biological processes and COPD-relevant traits. **A, B** Gene Ontology (GO) biological process (**A**) and Monarch Human Phenotype (**B**) enrichment analyses of the 50 protein-coding genes associated with significant promoter variants. **C** Integration of allelic effects on promoter MPRA activity with gene expression changes across inflamed lung cell states. Left: allelic effects (ALT – REF) across three assay conditions (A549 without a CMV enhancer, A549 with a CMV enhancer, and IMR-90 without a CMV enhancer). Filled and open circles indicate MPRA-significant and non-significant variants, respectively. NA, unavailable MPRA data. Right: gene expression differences between inflamed and lineage-matched reference states in lung single-nucleus RNA-sequencing data, calculated on the log_2_(1+ mean normalized expression) scale. Only significant gene–state comparisons are shown (FDR < 0.05; two-sided paired bootstrap *t*-tests with Benjamini–Hochberg correction). Horizontal error bars in both panels show 95% confidence intervals. Down, downregulated in inflamed states; Up, upregulated in inflamed states. Point size indicates –log_10_(FDR). AT1/AT2, alveolar type I/II epithelial cells; Adv., adventitial; Alv., alveolar; Sec, secretory; gCap, general capillary endothelial cells; suffix _i, inflamed state.

To further investigate the expression of genes associated with promoter variants across COPD-associated lung cell states, we analyzed lung single-nucleus RNA-sequencing data from a recent study.^15^ We compared gene expression in each of eight inflamed cell states with that in its lineage-matched reference state and identified 25 significant gene–cell state combinations involving 13 genes across seven inflamed cell states (Fig. 6C). For example, *TSPAN3*, whose promoter contains the Inr variant rs11072641 described above (Fig. 5C and D), showed higher expression in inflamed alveolar type I (AT1_i) and II (AT2_i) epithelial cell states than in their corresponding reference states. Notably, the A allele of rs11072641 (corresponding to the T allele in the reference genome) was previously reported to be significantly associated with the lung function trait FEV_1_/FVC ratio in GWAS,^29^ with the A allele (corresponding to REF) associated with higher *TSPAN3* promoter activity in our study.

Notably, a substantial proportion (54%) of the promoter-associated protein-coding genes were involved in biological processes related to stimulus response, signaling, or cell communication. These genes may contribute to COPD pathogenesis by functioning as ligands, receptors, or signaling mediators. For example, *CSF3* encodes granulocyte colony-stimulating factor (G-CSF), a cytokine ligand, which has been reported to be elevated in bronchoalveolar lavage fluid (BALF) from patients with COPD and to contribute to COPD pathogenesis by promoting lung inflammation and emphysema.^67,68^ In our study, the G allele of rs2227322, located in the *CSF3* promoter region, significantly increased promoter reporter activity by an average of 40% relative to the C allele in A549 cells, as measured by MPRA. In addition, *CSF3* expression was higher in the inflamed states of alveolar type II (AT2) cells, secretory cells (Sec), general capillary endothelial cells (gCap), and aerocytes (Fig. 6C).

*FGFR1* encodes fibroblast growth factor receptor 1, a receptor tyrosine kinase, whose protein levels have been reported to be elevated in the bronchial epithelium and airway smooth muscle of patients with COPD.^69^ In this study, the G allele of the *FGFR1* promoter variant rs4647906 significantly increased promoter reporter activity by an average of 71.6% relative to the A allele. Consistently, *FGFR1* expression was higher in the inflamed states of adventitial and alveolar fibroblasts (Fig. 6C).

*ARHGEF3* encodes a guanine nucleotide exchange factor that functions as a signaling mediator. The G allele of rs561078856 has a low frequency of only 0.22% in the 1000 Genomes Project population and significantly increased promoter reporter activity by 50.5% relative to the C allele in A549 cells in the presence of the CMV enhancer. Additionally, *ARHGEF3* expression was higher in the inflamed state of alveolar type I (AT1) cells (Fig. 6C). These findings suggest that promoter variants may contribute to COPD pathogenesis by modulating promoter activity and potentially altering the expression of proteins involved in signaling pathways, thereby influencing lung inflammation and the development and progression of COPD.

Furthermore, *GPX1* encodes the antioxidant enzyme glutathione peroxidase 1, and lower *GPX1* expression has been reported in bronchial epithelial cells from patients with COPD.^70,71^ In our study, the A allele of the *GPX1* promoter variant rs1800668 (with an allele frequency of 20.4% in the 1000 Genomes Project) significantly reduced promoter reporter activity by 22.9% relative to the G allele in IMR-90 cells, as measured by MPRA. These findings suggest that the A allele of rs1800668 may contribute to COPD pathogenesis by reducing *GPX1* promoter activity and potentially lowering *GPX1* expression, thereby compromising antioxidant defenses in the lung.

Notably, 37 of the 50 promoter variant-associated genes (74%; highlighted in bold in Table 1) did not overlap with the candidate target genes associated with enhancer variants. This finding demonstrates that MPRA-based screening of promoter variants provides a complementary and relatively independent approach to identifying COPD-associated candidate genes.

## Discussion

Here, we provide a comprehensive and integrated functional characterization of candidate genetic variants identified from COPD-related GWAS and WGS studies within major *cis*-regulatory elements. Our study substantially expands the scope of functional investigation of COPD-related noncoding variation by systematically screening variants across both enhancer and promoter elements, complementing and extending previous studies that primarily focused on the functional evaluation of enhancer variants at selected genomic loci. The systematic identification of functional variants, together with the prioritization of their potential target genes, provides a valuable resource for understanding how inherited noncoding variation may contribute to inter-individual differences in COPD susceptibility and lung function. These findings also provide a basis for future studies integrating functional variants with population-scale genetic data, clinical phenotypes, and environmental exposures to investigate their potential utility in COPD risk assessment and stratification.

A major finding of this study is that functional enhancer and promoter variants exhibited distinct patterns of TF-associated motif perturbation. Enhancer variants preferentially affected motifs associated with AP-1/ATF, ETS, GLIS2, and TEAD factors, with changes in normalized motif scores correlating with allelic differences in MPRA activity. These TF families regulate inflammatory responses, environmental adaptation, cell proliferation, and tissue remodeling. In particular, AP-1 links MAPK signaling, including ERK, JNK, and p38 pathways, to inflammatory transcriptional responses relevant to COPD, while ETS factors participate in signal-responsive transcription and developmental regulation.^72–75^ Hedgehog and Hippo signaling also contribute to airway epithelial differentiation, homeostasis, and repair, processes relevant to COPD-associated epithelial abnormalities.^52,76–78^ Consistent with these associations, MPRA-significant enhancer variants, but not promoter variants, were enriched for strong predicted alterations in signal-responsive TF motifs. These findings suggest that functional enhancer variants may preferentially influence sequence-dependent, signal-responsive transcriptional regulation and thereby contribute to COPD pathogenesis (Fig. 7).

**Fig. 7.**
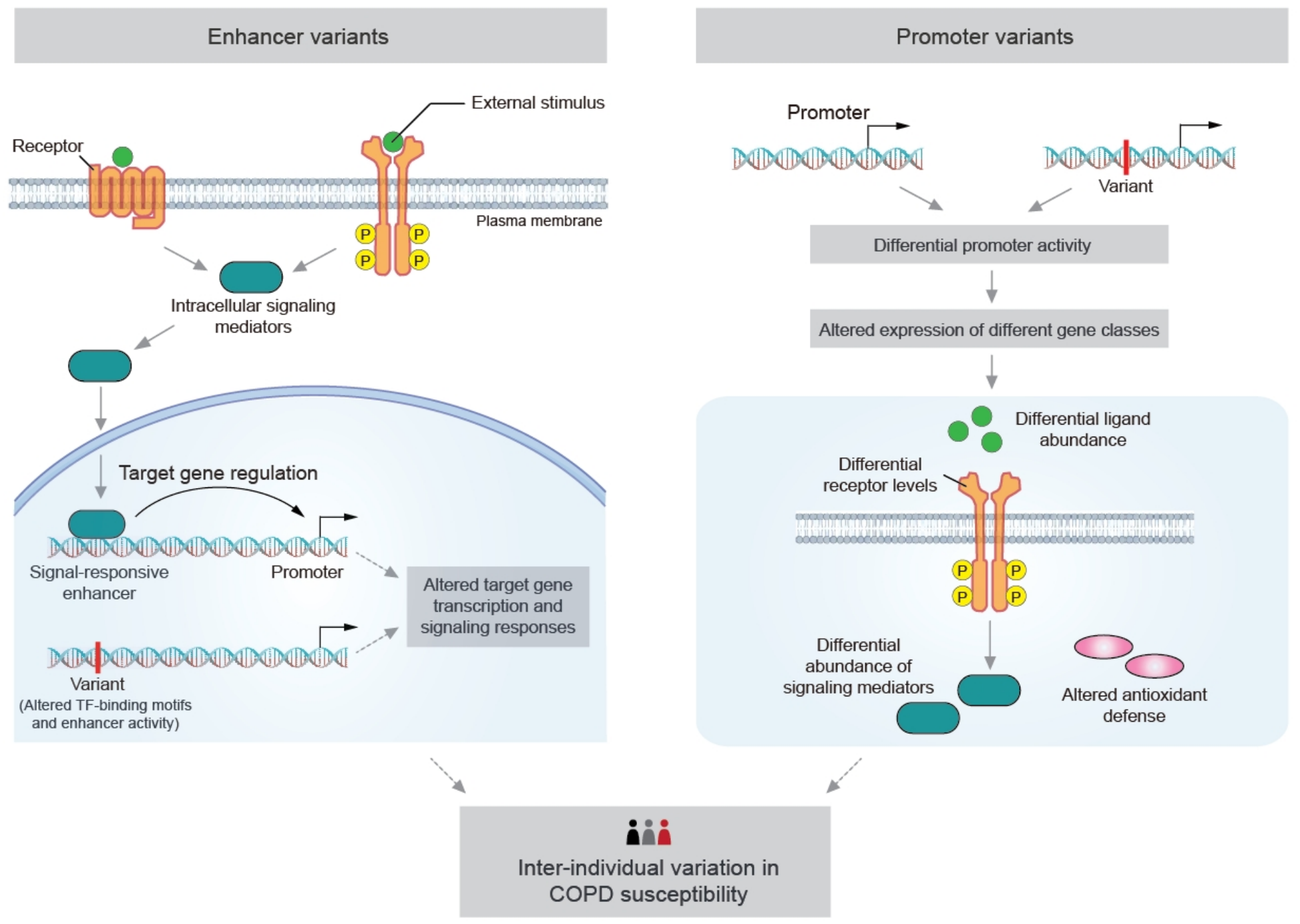
Proposed model linking enhancer and promoter variants to inter-individual variation in COPD susceptibility. Enhancer variants alter stimulus-responsive transcription, whereas promoter variants influence the expression of genes involved in signaling and antioxidant defense. Together, these distinct yet complementary regulatory effects may contribute to inter-individual variation in COPD susceptibility.

In contrast, functional promoter variants preferentially affected GC-rich motifs. Although promoters generally have higher GC content than enhancers,^79^ motifs affected by MPRA-significant promoter variants had significantly higher mean GC content than those affected by either MPRA-nonsignificant promoter variants or MPRA-significant enhancer variants. Thus, this pattern cannot be explained solely by the generally higher GC content of promoter regions, highlighting the importance of GC-rich elements in promoter-mediated regulation. Although promoter variants did not preferentially affect core promoter elements overall, rs11072641 provides an example of an Inr-disrupting variant in the *TSPAN3* promoter. Notably, *TSPAN3* expression was elevated in inflamed AT1_i and AT2_i epithelial cell states in COPD lungs, and rs11072641 has been associated with the FEV_1_/FVC ratio in a previous GWAS.^29^ These findings suggest that promoter variants may contribute to COPD-related transcriptional dysregulation through alterations in core promoter elements.

Beyond these sequence-level features, promoter variant-associated genes were enriched for lung disease-relevant traits, including respiratory disease biomarkers, the FEV_1_/FVC ratio, and pulmonary function measurements, with 40% (20/50) linked to these terms. Analysis of lung single-nucleus RNA-sequencing data from patients with COPD^15^ further identified 25 significant gene–cell state combinations involving 13 genes across seven inflamed cell states, including *TSPAN3*. These findings support the potential disease relevance of promoter variant-associated genes and suggest that altered expression in COPD-associated cellular contexts may contribute to disease pathogenesis.

Another important finding was that more than half of the promoter variant-associated genes were associated with biological processes related to responses to stimuli, signaling, or cell communication, with many encoding ligands, receptors, or signaling mediators. For example, *CSF3*, *FGFR1*, and *ARHGEF3*, representing these three functional categories, respectively, also showed altered expression in at least one inflamed cell state in the single-nucleus RNA-sequencing analysis. Notably, aberrant expression of *CSF3* and *FGFR1* has also been reported in samples from patients with COPD.^67–69^ The variant rs561078856, associated with *ARHGEF3*, has a very low population allele frequency of 0.22%, suggesting that it represents a rare candidate variant potentially relevant to COPD susceptibility, although its contribution requires further investigation.

In addition, antioxidant defense is widely recognized as an essential mechanism for protecting the lungs against COPD-associated injury. For example, the antioxidant enzyme *GPX1* has been reported to be significantly downregulated in bronchial epithelial cells from patients with COPD.^70,71^ Among the promoter variants identified in our study, the A allele of rs1800668, located in the *GPX1* promoter region, significantly reduced promoter reporter activity by 22.9% compared with the G allele, suggesting that genetic variation affecting the promoter activity of antioxidant genes such as *GPX1* could potentially influence antioxidant defense in the lungs of patients with COPD.

Taken together, our findings reveal that functional enhancer and promoter variants identified from COPD-related GWAS and WGS studies may contribute to COPD susceptibility through distinct yet complementary regulatory architectures. First, enhancer variants preferentially alter TF-associated motifs linked to cellular responses to stimuli, whereas promoter variants preferentially affect GC-rich motifs. Second, enhancer variants may influence target gene expression through altered enhancer activity, whereas promoter variants may affect gene expression through changes in promoter activity, potentially involving core promoter elements such as the Inr motif. Third, enhancer variants tend to affect signaling-responsive regulatory programs, whereas promoter variants are more closely associated with genes involved in signaling pathways and antioxidant defense. Thus, these two classes of variants may contribute to COPD susceptibility through distinct but complementary effects on gene regulation (Fig. 7).

Finally, although MPRA is an established and widely adopted approach for high-throughput functional screening of noncoding genetic variants, previous studies have primarily focused on enhancer variants. Here, we extend MPRA to the parallel functional screening of both enhancer and promoter variants. Importantly, promoter variants offer the advantage of more direct target gene assignment, facilitating the identification of disease-associated candidate genes. Moreover, incorporating promoter variant screening substantially expanded the set of candidate genes identified in our study. Notably, 37 of the 50 promoter-variant-associated genes (74%) did not overlap with the candidate target genes associated with MPRA-significant enhancer variants, highlighting the complementary contribution of promoter variant screening. Collectively, our study provides a scalable and broadly applicable framework for identifying functional noncoding variants and prioritizing disease-associated candidate genes.

### Limitations of the study

This study has several limitations. First, MPRA evaluates variant effects in reporter constructs rather than native chromosomal contexts. Although our 263-bp sequences are relatively long compared with those used in previous studies, they may not capture effects requiring broader sequence contexts. Second, assays were performed in selected lung-derived cell models. Although plasmid-based assays are less constrained by endogenous chromatin organization, cell-type-specific differences in transcription factor abundance and activity may influence regulatory effects. Finally, although variants were selected from COPD-associated GWAS and whole-genome sequencing studies, with additional variants identified through linkage disequilibrium (LD) expansion, their functional effects do not establish a direct causal role in COPD. Further genome-editing experiments, validation in disease-relevant models, and genetic and clinical studies are needed to clarify their contributions to COPD development and progression.

## Data availability

The processed results are provided in the article and Supplementary Materials. Candidate genetic variants identified from COPD-related GWAS and WGS studies are listed in Table S3. The sequences of the synthesized oligonucleotides are provided in Table S4, and the measured MPRA activities are reported in Table S5. Predicted changes in transcription factor (TF)-associated motifs are presented in Table S6. Candidate target genes linked to MPRA-significant enhancer variants are listed in Table S8.

## Authors’ contributions

Conceptualization: Y.W., Y.G., and W.G.; Methodology: Y.W., Y.G., and W.G.; Formal analysis: Y.W., Y.G., and W.G.; Investigation: Y.W., Y.G., and W.G.; Resources: W.G. and Y.G.; Writing – original draft: Y.W., Y.G., and W.G.; Writing – review and editing: Y.W., Z.Z., Z.Y., Z.L., G.Z., W.W., Y.G., and W.G.; Funding acquisition: W.G. and Y.G.; Supervision: W.G. and Y.G.

## Acknowledgements

We thank Dr. Tao Wu and Dr. Shuang Cui from the Dr. Guo’s group for their valuable suggestions and discussions.

## Ethics approval and consent to participate

Not applicable.

## References

1. Christenson SA, Smith BM, Bafadhel M, Putcha N. Chronic obstructive pulmonary disease. Lancet. 2022;399(10342):2227–2242.

2. Adeloye D, Song PG, Zhu YJ, et al. Global, regional, and national prevalence of, and risk factors for, chronic obstructive pulmonary disease (COPD) in 2019: a systematic review and modelling analysis. Lancet Respir Med. 2022;10(5):447–458.

3. Agusti A, Singh D, Faner R. Treatment of chronic obstructive pulmonary disease: current pipeline and new opportunities. Nat Rev Drug Discov. 2026;25(2):98–115.

4. Institute for Health Metrics and Evaluation (IHME). Global Burden of Disease 2023: Findings from the GBD 2023 Study. Seattle, WA: IHME, 2025.

5. Cao Z, Tong XL, He L, et al. Burden of chronic obstructive pulmonary disease and its attributable risk factors in 204 countries and territories, 1990-2021: results from the Global Burden of Disease Study 2021. BMJ Public Health. 2026;4(1):e002489.

6. Gu WC, Wang LX, Deng GP, et al. Knockdown of long noncoding RNA MIAT attenuates cigarette smoke-induced airway remodeling by downregulating miR-29c-3p-HIF3A axis. Toxicol Lett. 2022;357:11–19.

7. Boers E, Allen A, Barrett M, et al. Forecasting the Global Economic and Health Burden of COPD From 2025 Through 2050. Chest. 2025;168(4):880–889.

8. Agustí A, Celli BR, Criner GJ, et al. Global Initiative for Chronic Obstructive Lung Disease 2023 Report: GOLD Executive Summary. Eur Respir J. 2023;61(4):2300239.

9. Soriano JB, Zielinski J, Price D. Screening for and early detection of chronic obstructive pulmonary disease. Lancet. 2009;374(9691):721–732.

10. Aaron SD, de Oca MM, Celli B, et al. Early Diagnosis and Treatment of Chronic Obstructive Pulmonary Disease The Costs and Benefits of Case Finding. Am J Respir Crit Care Med. 2024;209(8):928–937.

11. Postma DS, Bush A, van den Berge M. Risk factors and early origins of chronic obstructive pulmonary disease. Lancet. 2015;385(9971):899–909.

12. Gu WC, Yuan YP, Wang LX, et al. Long non-coding RNA TUG1 promotes airway remodelling by suppressing the miR-145-5p/DUSP6 axis in cigarette smoke-induced COPD. J Cell Mol Med. 2019;23(11):7200–7209.

13. Ingebrigtsen T, Thomsen SF, Vestbo J, et al. Genetic influences on chronic obstructive pulmonary disease - A twin study. Respir Med. 2010;104(12):1890–1895.

14. Silverman EK. Genetics of COPD. Annu Rev Physiol. 2020;82:413–431.

15. Zhang YN, Wei HH, Nouws J, et al. Aberrant cellular communities underlying disease heterogeneity in chronic obstructive pulmonary disease. Nat Genet. 2026;58(2):376–391.

16. Cho MH, McDonald MLN, Zhou XB, et al. Risk loci for chronic obstructive pulmonary disease: a genome-wide association study and meta-analysis. Lancet Respir Med. 2014;2(3):214–225.

17. Chen W, Brehm JM, Manichaikul A, et al. A Genome-Wide Association Study of Chronic Obstructive Pulmonary Disease in Hispanics. Ann Am Thorac Soc. 2015;12(3):340–348.

18. Busch R, Hobbs BD, Zhou J, et al. Genetic Association and Risk Scores in a Chronic Obstructive Pulmonary Disease Meta-analysis of 16,707 Subjects. Am J Respir Cell Mol Biol. 2017;57(1):35–46.

19. Hobbs BD, de Jong K, Lamontagne M, et al. Genetic loci associated with chronic obstructive pulmonary disease overlap with loci for lung function and pulmonary fibrosis. Nat Genet. 2017;49(3):426–432.

20. Prokopenko D, Sakornsakolpat P, Fier HL, et al. Whole-Genome Sequencing in Severe Chronic Obstructive Pulmonary Disease. Am J Respir Cell Mol Biol. 2018;59(5):614–622.

21. Sakornsakolpat P, Prokopenko D, Lamontagne M, et al. Genetic landscape of chronic obstructive pulmonary disease identifies heterogeneous cell-type and phenotype associations. Nat Genet. 2019;51(3):494–505.

22. Ragland MF, Benway CJ, Lutz SM, et al. Genetic Advances in Chronic Obstructive Pulmonary Disease Insights from COPDGene. Am J Respir Crit Care Med. 2019;200(6):677–690.

23. Joo J, Hobbs BD, Cho MH, Himes BE. Trait Insights Gained by Comparing Genome-Wide Association Study Results using Different Chronic Obstructive Pulmonary Disease Definitions. AMIA Jt Summits Transl Sci Proc. 2020:278–287.

24. Zhao XT, Qiao D, Yang CJ, et al. Whole genome sequence analysis of pulmonary function and COPD in 19,996 multi-ethnic participants. Nat Commun. 2020;11(1):5182.

25. Sakaue S, Kanai M, Tanigawa Y, et al. A cross-population atlas of genetic associations for 220 human phenotypes. Nat Genet. 2021;53(10):1415–1424.

26. Liu CY, Ran R, Li XL, Liu GH, Xie XY, Li J. Genetic Variants Associated with Chronic Obstructive Pulmonary Disease Risk: Cumulative Epidemiological Evidence from Meta-Analyses and Genome-Wide Association Studies. Can Respir J. 2022;2022:3982335.

27. Zhou W, Kanai M, Wu KHH, et al. Global Biobank Meta-analysis Initiative: Powering genetic discovery across human disease. Cell Genom. 2022;2(10):100192.

28. Cosentino J, Behsaz B, Alipanahi B, et al. Inference of chronic obstructive pulmonary disease with deep learning on raw spirograms identifies new genetic loci and improves risk models. Nat Genet. 2023;55(5):787–795.

29. Shrine N, Izquierdo AG, Chen J, et al. Multi-ancestry genome-wide association analyses improve resolution of genes and pathways influencing lung function and chronic obstructive pulmonary disease risk. Nat Genet. 2023;55(3):410–422.

30. Lin WD, Liao WL, Chen WC, Liu TY, Chen YC, Tsai FJ. Genome-wide association study identifies novel susceptible loci and evaluation of polygenic risk score for chronic obstructive pulmonary disease in a Taiwanese population. BMC Genomics. 2024;25(1):607.

31. Verma A, Huffman JE, Rodriguez A, et al. Diversity and scale: Genetic architecture of 2068 traits in the VA Million Veteran Program. Science. 2024;385(6706):eadj1182.

32. Cerezo M, Sollis E, Ji Y, et al. The NHGRI-EBI GWAS Catalog: standards for reusability, sustainability and diversity. Nucleic Acids Res. 2025;53(D1):D998–D1005.

33. Gallagher MD, Chen-Plotkin AS. The Post-GWAS Era: From Association to Function. Am J Hum Genet. 2018;102(5):717–730.

34. Zhu XY, Zhang YT, Yin ZH, et al. Three-Dimensional Chromosomal Landscape Revealing miR-146a Dysfunctional Enhancer in Lupus and Establishing a CRISPR-Mediated Approach to Inhibit the Interferon Pathway. Arthritis Rheumatol. 2024;76(3):384–395.

35. Castaldi PJ, Guo F, Qiao DD, et al. Identification of Functional Variants in the FAM13A Chronic Obstructive Pulmonary Disease Genome-Wide Association Study Locus by Massively Parallel Reporter Assays. Am J Respir Crit Care Med. 2019;199(1):52–61.

36. Gong L, Guo F, Srinivasan D, et al. Interrogation of functional variants in COPD GWAS loci by massively parallel reporter assays. Am J Respir Cell Mol Biol. 2026:aanag179.

37. Chang CC, Chow CC, Tellier LCAM, Vattikuti S, Purcell SM, Lee JJ. Second-generation PLINK: rising to the challenge of larger and richer datasets. Gigascience. 2015;4:7.

38. Coetzee SG, Hazelett DJ. motifbreakR v2: expanded variant analysis including indels and integrated evidence from transcription factor binding databases. Bioinform Adv. 2024;4(1):vbae162.

39. Vorontsov IE, Eliseeva IA, Zinkevich A, et al. HOCOMOCO in 2024: a rebuild of the curated collection of binding models for human and mouse transcription factors. Nucleic Acids Res. 2024;52(D1):D154–163.

40. Muerdter F, Boryn LM, Woodfin AR, et al. Resolving systematic errors in widely used enhancer activity assays in human cells. Nat Methods. 2018;15(2):141–149.

41. Bergman DT, Jones TR, Liu V, et al. Compatibility rules of human enhancer and promoter sequences. Nature. 2022;607(7917):176–184.

42. Klein JC, Agarwal V, Inoue F, et al. A systematic evaluation of the design and context dependencies of massively parallel reporter assays. Nat Methods. 2020;17(11):1083–1091.

43. Hansen TJ, Hodges E. ATAC-STARR-seq reveals transcription factor-bound activators and silencers within chromatin-accessible regions of the human genome. Genome Res. 2022;32(8):1529–1541.

44. Agarwal V, Inoue F, Schubach M, et al. Massively parallel characterization of transcriptional regulatory elements. Nature. 2025;639(8054):411–420.

45. Pulverer BJ, Kyriakis JM, Avruch J, Nikolakaki E, Woodgett JR. Phosphorylation of C-Jun Mediated by Map Kinases. Nature. 1991;353(6345):670–674.

46. Gille H, Kortenjann M, Thomae O, et al. Erk Phosphorylation Potentiates Elk-1-Mediated Ternary Complex-Formation and Transactivation. EMBO J. 1995;14(5):951–962.

47. Lu D, Chen J, Hai T. The regulation of ATF3 gene expression by mitogen-activated protein kinases. Biochem J. 2007;401(2):559–567.

48. Zhao B, Ye X, Yu JD, et al. TEAD mediates YAP-dependent gene induction and growth control. Genes Dev. 2008;22(14):1962–1971.

49. Li B, Rauhauser AA, Dai J, et al. Increased hedgehog signaling in postnatal kidney results in aberrant activation of nephron developmental programs. Hum Mol Genet. 2011;20(21):4155–4166.

50. Gaffey K, Reynolds S, Plumb J, Kaur M, Singh D. Increased phosphorylated p38 mitogen-activated protein kinase in COPD Lungs. Eur Respir J. 2013;42(1):28–41.

51. LaCanna R, Liccardo D, Zhang P, et al. Yap/Taz regulate alveolar regeneration and resolution of lung inflammation. J Clin Invest. 2019;129(5):2107–2122.

52. Peng T, Frank DB, Kadzik RS, et al. Hedgehog actively maintains adult lung quiescence and regulates repair and regeneration. Nature. 2015;526(7574):578–582.

53. Cho MH, Boutaoui N, Klanderman BJ, et al. Variants in FAM13A are associated with chronic obstructive pulmonary disease. Nat Genet. 2010;42(3):200–202.

54. Jiang ZQ, Lao TT, Qiu WL, et al. A Chronic Obstructive Pulmonary Disease Susceptibility Gene, FAM13A, Regulates Protein Stability of β-Catenin. Am J Respir Crit Care Med. 2016;194(2):185–197.

55. Zhu JY, Wang FX, Feng XY, Li BB, Ma LQ, Zhang J. Family with sequence similarity 13 member A mediates TGF-β1-induced EMT in small airway epithelium of patients with chronic obstructive pulmonary disease. Respir Res. 2021;22(1):192.

56. Chen CC, Li Y, Gu YY, et al. Massively parallel variant-to-function mapping determines functional regulatory variants of non-small cell lung cancer. Nat Commun. 2025;16(1):1391.

57. Lamontagne M, Bérubé JC, Obeidat M, et al. Leveraging lung tissue transcriptome to uncover candidate causal genes in COPD genetic associations. Hum Mol Genet. 2018;27(10):1819–1829.

58. Saferali A, Kim W, Chase RP, et al. Overlap between COPD genetic association results and transcriptional quantitative trait loci. HGG Adv. 2026;7(1):100493.

59. Moll M, Jackson VE, Yu B, et al. A systematic analysis of protein-altering exonic variants in chronic obstructive pulmonary disease. Am J Physiol Lung Cell Mol Physiol. 2021;321(1):L130–143.

60. Kim W, Hu XW, Kim K, et al. Whole genome sequence analysis of pulmonary function and COPD in 44,287 multi-ancestry participants. Genome Biol. 2026;27(1):28.

61. Li HL, House JS, Nichols CE, et al. Adam19 Deficiency Impacts Pulmonary Function: Human GWAS Follow-up in a Mouse Knockout Model. Lung. 2024;202(5):659–672.

62. Guo Y, Xu Q, Canzio D, et al. CRISPR Inversion of CTCF Sites Alters Genome Topology and Enhancer/Promoter Function. Cell. 2015;162(4):900–910.

63. Tang Z, Luo OJ, Li X, et al. CTCF-Mediated Human 3D Genome Architecture Reveals Chromatin Topology for Transcription. Cell. 2015;163(7):1611–1627.

64. Guo Y, Al-Jibury E, Garcia-Millan R, et al. Chromatin jets define the properties of cohesin-driven in vivo loop extrusion. Mol Cell. 2022;82(20):3769–3780.

65. Banigan EJ, Tang W, van den Berg AA, et al. Transcription shapes 3D chromatin organization by interacting with loop extrusion. Proc Natl Acad Sci U S A. 2023;120(11):e2210480120.

66. Marciano BE, Olivier KN, Folio LR, et al. Pulmonary Manifestations of GATA2 Deficiency. Chest. 2021;160(4):1350–1359.

67. Tsantikos E, Lau M, Castelino CMN, et al. Granulocyte-CSF links destructive inflammation and comorbidities in obstructive lung disease. J Clin Invest. 2018;128(6):2406–2418.

68. Hsu AT, O’Donoghue RJJ, Tsantikos E, et al. An unconventional T cell nexus drives HCK-mediated chronic obstructive pulmonary disease in mice. Ebiomedicine. 2025;115:105707.

69. Kranenburg AR, Willems-Widyastuti A, Mooi WJ, et al. Chronic obstructive pulmonary disease is associated with enhanced bronchial expression of FGF-1, FGF-2, and FGFR-1. J Pathol. 2005;206(1):28–38.

70. Geraghty P, Baumlin N, Salathe MA, Foronjy RF, D’Armiento JM. Glutathione Peroxidase-1 Suppresses the Unfolded Protein Response upon Cigarette Smoke Exposure. Mediators Inflamm. 2016;2016:9461289.

71. Geraghty P, Hardigan AA, Wallace AM, et al. The Glutathione Peroxidase 1-Protein Tyrosine Phosphatase 1B-Protein Phosphatase 2A Axis A Key Determinant of Airway Inflammation and Alveolar Destruction. Am J Respir Cell Mol Biol. 2013;49(5):721–730.

72. Yu Y, Yang AL, He X, et al. Soluble epoxide hydrolase deficiency attenuates airway inflammation in COPD via IRE1α/JNK/AP-1 signaling pathway. J Inflamm (Lond). 2023;20(1):36.

73. Chung KF, Adcock IM. Multifaceted mechanisms in COPD: inflammation, immunity, and tissue repair and destruction. Eur Respir J. 2008;31(6):1334–1356.

74. Yordy JS, Muise-Helmericks RC. Signal transduction and the Ets family of transcription factors. Oncogene. 2000;19(55):6503–6513.

75. Yang JX, Yuan YP, Wang LX, et al. Suppression of long noncoding RNA SNHG6 alleviates cigarette smoke-induced lung inflammation by modulating NF-κB signaling. Environ Toxicol. 2024;39(5):2634–2641.

76. Belgacemi R, Luczka E, Ancel J, et al. Airway epithelial cell differentiation relies on deficient Hedgehog signalling in COPD. Ebiomedicine. 2020;51:102572.

77. Chen Q, Wisman M, Nwozor KO, et al. COPD susceptibility gene HHIP regulates repair genes in airway epithelial cells and repair within the epithelial-mesenchymal trophic unit. Am J Physiol Lung Cell Mol Physiol. 2025;328(6):L772–784.

78. Hicks-Berthet J, Ning BT, Federico A, et al. Yap/Taz inhibit goblet cell fate to maintain lung epithelial homeostasis. Cell Rep. 2021;36(2):109347.

79. Colbran LL, Chen L, Capra JA. Sequence Characteristics Distinguish Transcribed Enhancers from Promoters and Predict Their Breadth of Activity. Genetics. 2019;211(4):1205–1217.

80. Yin ZH, Wang YF, Hou GJ, et al. DNA sequence quantitatively encodes CTCF-binding affinity at genome scale. bioRxiv. 2026.

