## Supplementary methods, figures and tables for "Functional mapping of noncoding regulatory variants prioritizes candidate genes associated with chronic obstructive pulmonary disease"

#### Supplementary Methods, Figures S1 to S6, and Tables S1, S2 and S9

### Supplementary Methods

#### Candidate variant identification

COPD-related candidate genetic variants were compiled from the NHGRI–EBI GWAS Catalog and published GWAS and whole-genome sequencing studies.[1–17] This set was then expanded by including variants in strong linkage disequilibrium (LD; $r^2 > 0.8$) within ±500 kb of each reported variant. LD was calculated using PLINK 1.9 and genotypes from the 1000 Genomes Project reference panel on GRCh38.[18] To prioritize variants in lung regulatory regions, we integrated 11 ATAC-seq and 15 H3K27ac ChIP-seq datasets from ENCODE, covering human lung tissues and cell lines (Table S2). ATAC-seq and H3K27ac peaks were merged separately, and only variants overlapping both the merged peak sets were retained. Variants within -242 to +20 bp of an annotated transcription start site (TSS) were designated promoter candidates, whereas the remaining variants were designated enhancer candidates. In total, 1,900 enhancer and 330 promoter candidate variants were selected for downstream MPRA experiments (Table S3).

#### Oligonucleotide design and synthesis

For each variant, a 263-bp sequence was designed for each allele. For promoter variants, the region spanning −242 to +20 bp relative to the TSS was selected, with all sequences oriented in the direction of transcription. Because multiple TSS annotations may exist for the same gene, each TSS annotation associated with a given variant was evaluated separately. We also designed 40 sequences as negative controls. Of these, 20 were randomly selected from genomic regions that did not overlap with either the merged ATAC-seq or H3K27ac peaks. For each of these 20 sequences, a dinucleotide-preserving shuffled counterpart was generated using uShuffle v1.2.2,[19] yielding an additional 20 negative-control sequences. Widely used CMV and SV40 enhancers or promoters were included as positive controls. All sequences are listed in Table S4.

An 18-bp adapter (5′-ACAAGTTCAGCGTGTCCG-3′) and a 19-bp adapter (5′-GAAGGCTACGTCCAGGAGC-3′) were added to the 5′ and 3′ ends of enhancer sequences, respectively. For promoter sequences, an 18-bp adapter (5′-AAGATGGAACCGCTGGAG-3′) and a 19-bp adapter (5′-CATCTCATCTACCTCCCGG-3′) were added to the 5′ and 3′ ends, respectively. The resulting 300-bp oligonucleotides were synthesized by Twist Bioscience.

#### MPRA plasmid construction and plasmid DNA sequencing

The enhancer and promoter oligonucleotide libraries were each amplified using NEBNext Ultra II Q5 Master Mix (NEB, M0544) in eight 30-μL PCR reactions (98°C for 30 s; 16–17 cycles of 98°C for 10 s, 65°C for 15 s, and 72°C for 20 s; and a final extension at 72°C for 2 min). During amplification, random 16-bp barcodes were added. Primers used in the study were provided in Table S1. PCR products were purified using 1 × volume DNA FragSelect XP Magnetic Beads (Smart-Lifesciences, S3801).

These amplified enhancer or promoter PCR products were cloned into the corresponding digested vectors using the ClonExpress Ultra One Step Cloning Kit V2 (Vazyme, C116). Specifically, the amplified enhancer sequences were cloned into the AgeI-HF (NEB, R3552) and SalI-HF (NEB, R3138) restriction sites of the hSTARR-seq_ORI vector (Addgene #99296). The amplified promoter sequences were cloned into the ApaI (NEB, R0114) and KpnI-HF (NEB, R3142) restriction sites of the hSTARR-seq_SCP1 vector_blocking 4 (Addgene #99319). In the hSTARR-seq_SCP1 vector_blocking 4, the designated enhancer insertion site was either deleted

(−CMV) or replaced with a CMV enhancer (+CMV).

Plasmids were then transformed into Stbl3 chemically competent cells (WEIDI, DL1046). Serial dilutions of the transformed bacterial suspensions were plated on LB agar supplemented with ampicillin to estimate the number of independent transformants, which exceeded 10-fold the library complexity. The transformed cells were expanded in LB broth supplemented with ampicillin for 12–16 h. Plasmid regions containing the enhancer or promoter sequences and their associated barcodes were PCR-amplified and sequenced on an Illumina NovaSeq 6000 platform using 2 × 250-bp paired-end reads to establish sequence–barcode associations.

#### Cell culture and MPRA plasmid transfection

A549 and IMR-90 cells were obtained from the National Collection of Authenticated Cell Cultures, Chinese Academy of Sciences (Shanghai, China). A549 cells were cultured in RPMI 1640 medium (Gibco, 11875) supplemented with 10% (v/v) fetal bovine serum (FBS; Royacel, RYS-KF22) and 1% penicillin–streptomycin (Gibco, 1514). IMR-90 cells were cultured in Dulbecco’s modified Eagle’s medium (DMEM; Gibco, 11995) supplemented with 10% (v/v) FBS (Sigma) and 1% penicillin–streptomycin. IMR-90 cells were used at a cumulative population doubling level of ≤30. Both cell lines were maintained at 37°C with 5% $CO_2$.

At approximately 80% confluence, the culture medium was replaced with medium without penicillin–streptomycin. Cells were then transfected with the MPRA plasmid libraries using Lipofectamine LTX Reagent with PLUS Reagent (Thermo Fisher, 15338100). Six hours after transfection, the medium containing the transfection complexes was replaced with fresh complete medium. Each MPRA experiment was performed in three biological replicates.

#### RNA extraction, cDNA synthesis and barcode sequencing

Thirty hours after transfection, total RNA was extracted using TRIzol Reagent (Thermo Fisher, 15596026CN) and treated with RNase-free DNase I (NEB, M0303L) to remove residual DNA. RNA was subsequently purified using the MEGAclear Transcription Clean-Up Kit (Thermo Fisher, AM1908). First-strand cDNA was synthesized using the ProtoScript II First Strand cDNA Synthesis Kit (NEB, E6560) and an RT primer (5′-CAAACTCATCAATGTATCTTATCATG-3′). The cDNA was purified using 1.8× volume of XP Beads, and the barcode regions of the enhancer and promoter sequences were amplified separately using intron-spanning primer pairs. The enhancer and promoter PCR products were purified using 0.8× and 1.2× volumes of beads, respectively, and sequenced on an Illumina NovaSeq 6000 platform using 2 × 150-bp paired-end reads.

#### MPRA data processing and statistical analysis

To link enhancer and promoter sequences to their corresponding barcodes, paired-end plasmid DNA reads spanning each designed oligo sequence and its barcode were merged using NGmerge v0.3 (-m 30 -p 0.05). Adapters and constant sequences were removed using Cutadapt v2.6. Barcodes associated with more than one oligo were excluded from the mapping process. The barcode–oligo pairs supported by at least five reads were retained to establish the barcode–oligo mapping.

Barcodes were extracted from cDNA reads using Cutadapt v2.6 and assigned to oligos using the established barcode–oligo mapping. Read counts were summed across all barcodes assigned to each oligo, separately for plasmid DNA and cDNA. Each tested sequence was required to be detected in all three biological replicates, and both alleles (alternative [ALT] and reference [REF]) of each variant had to be detected for the variant to be included in downstream analyses. Next, plasmid DNA and cDNA read counts were normalized to reads per million (RPM), and MPRA activities were calculated as $\log_2(\mathrm{RPM}_{\mathrm{RNA}}/\mathrm{RPM}_{\mathrm{DNA}})$, hereafter referred to as $\log_2(\mathrm{RNA}/\mathrm{DNA})$.

We identified sequences with enhancer or promoter activity using the following statistical approach. First, within each biological replicate, activity scores were adjusted by subtracting the median activity of negative controls. Second, a linear model was then fitted for each oligo to estimate its mean adjusted activity and residual variance. These estimates were subsequently used to perform empirical Bayes-moderated *t*-tests with the treat function in limma v3.68.4.[20–22] We set the minimum activity threshold to the median absolute deviation (MAD) of the negative-control oligos. The resulting *P* values were adjusted using the Benjamini–Hochberg method. Sequences with significantly increased activity (FDR < 0.05) were classified as active enhancer or promoter elements.

MPRA-significant REF–ALT pairs were defined as those meeting all three criteria: an FDR < 0.05, an absolute difference in mean $\log_2$ activity of at least $\log_2(1.25)$, and at least one allele classified as an active sequence. To calculate the FDR, a linear model was fitted to each REF–ALT pair to estimate the mean activity difference between alleles while accounting for variation among biological replicates (Oligo activity ~ Allele + Biological replicate). The estimated allelic effects and residual variances were then used for empirical Bayes-moderated *t*-tests implemented in limma. The resulting *P* values were adjusted using the Benjamini–Hochberg method.

#### Quantification of allelic TF motif alterations

Allelic differences in transcription factor (TF) motif binding scores were quantified using motifbreakR v2.26.0 with motifs from the HOCOMOCO v14 CORE database.[23,24] Strong allelic motif alterations were defined by a motif-match *P* value $<10^{-4}$ for at least one allele and an absolute difference in motif binding scores of at least 0.7 between the REF and ALT alleles. The results were further filtered using ENCODE RNA-seq data from A549 (ENCSR000CON) and IMR-90 (ENCSR000CTQ), retaining only TFs with transcripts per million (TPM) >1 in both biological replicates of the corresponding dataset.

#### TF motif enrichment and correlation analyses

TF enrichment was assessed separately for enhancer and promoter variants using the union of MPRA-significant variants from A549 and IMR-90. The non-significant control comprised variants with allelic-test FDR ≥0.05 in all valid MPRA comparisons. For each TF, variants with and without strong allelic motif alterations were counted in each set, and a one-sided Fisher’s exact test assessed whether the proportion of variants with strong allelic motif alterations was higher in the significant set.

For each TF, Pearson correlation coefficients were calculated between allelic changes in normalized motif binding score (ΔPCT, ALT – REF) and MPRA allelic effects (ALT – REF in $\log_2$ activity), separately for enhancer and promoter assays in each cell type. PCT represents the motif binding score scaled to 0–1 using the theoretical minimum and maximum scores of each motif model, placing scores from different models on a common scale. All variants passing QC with motif matches for the corresponding TF were included, regardless of MPRA significance or motif alteration strength. For promoter variants tested in multiple oligo sequence contexts, MPRA allelic effects were averaged across contexts. TFs with fewer than five matched variants were excluded.

#### Analysis of TF motif GC content

GC content was calculated from motif probability matrices as $\frac{100}{L}\sum_{j=1}^{L}[P_j(\mathrm{C}) + P_j(\mathrm{G})]$, where $P_j(\mathrm{C})$ and $P_j(\mathrm{G})$ are the probabilities of C and G at position $j$, respectively, and $L$ is motif length.[25] When multiple distinct motifs for the same TF showed strong allelic motif alterations at a variant, their GC contents were averaged for that variant-TF pair. GC values were compared between MPRA-significant and non-significant control variants (FDR $\geq 0.05$) separately for promoter and enhancer assays, and between MPRA-significant promoter and enhancer variants. For each comparison, the Mann-Whitney effect quantified the relative ordering of motif GC values between the two groups. The standard error of this effect was estimated with variants treated as clusters to account for dependence among TF hits from the same variant. A two-sided Wald test used the Mann-Whitney effect and its standard error to assess statistical significance.

#### Analysis of signal-responsive TFs

Signal-responsive TFs were curated based on their documented roles in signal-dependent transcriptional regulation, encompassing MAPK, cAMP, immune, developmental, and nuclear receptor signaling, as well as cellular stress responses. Curation integrated KEGG[26] and Reactome pathway annotations,[27] nuclear receptor classification and ligand information from the IUPHAR/BPS Guide to PHARMACOLOGY,[28] and functional annotations from reviewed UniProtKB entries. The final set comprised 98 TFs. The proportions of variants harboring alterations in signal-responsive TF motifs were calculated for different variant categories. Two-sided Fisher’s exact tests were used to compare these proportions across four pairs of variant categories: (i) MPRA-significant versus non-significant promoter variants; (ii) MPRA-significant versus non-significant enhancer variants; (iii) MPRA-significant enhancer versus promoter variants; and (iv) non-significant enhancer versus non-significant promoter variants.

#### Linking enhancer variants to candidate target genes

Candidate target genes were identified for each MPRA-significant enhancer variant by integrating eQTL, meQTL, activity-by-contact (ABC) and Hi-C chromatin interaction data. First, significant lung cis-eQTL variant–gene associations were obtained from GTEx v11 (GTEx_Analysis_v11_eQTL.tar; https://gtexportal.org/home/downloads/adult-gtex/qtl).[29] Second, lung cis-meQTL data from the eGTEx DNA methylation resource (https://gtexportal.org/home/downloads/egtex/methylation) were used to link variants to CpG sites.[30] Matched CpG sites were linked to candidate genes using promoter-proximal gene annotations in the official Illumina Infinium MethylationEPIC v1.0 B5 manifest. Third, ABC predictions were generated using the model described previously.[31] ABC models were established for A549, IMR-90, and lung tissue using the corresponding ATAC-seq and H3K27ac ChIP-seq datasets listed in Table S2, together with ENCODE Hi-C datasets for A549 (ENCSR662QKG), IMR-90 (ENCSR345VTI), and left lung (ENCSR892BZA). ABC-predicted regulatory elements were assigned to the target genes using an ABC score threshold of 0.025. Fourth, Hi-C loops were obtained from ENCODE for A549 (ENCSR662QKG), IMR-90 (ENCSR345VTI) and lung tissues (ENCSR305GRJ, ENCSR892BZA, ENCSR446NJD, ENCSR068FXF, ENCSR749PID and ENCSR673UZF). A variant was linked to a gene when the variant-containing enhancer overlapped one loop anchor and the gene TSS overlapped the opposite loop anchor.

In addition to these four approaches, Hi-C contact domains (Arrowhead score $\geq 0.6$) from

A549 (ENCSR662QKG), IMR-90 (ENCSR345VTI) and left lung (ENCSR892BZA) were used to identify additional potential target genes.

#### CRISPRi and RT-qPCR

Each single-guide RNA (sgRNA) was cloned into the pLV hU6-sgRNA hUbC-dCas9-KRAB-T2a-Puro plasmid (Addgene #71236). After verification by Sanger sequencing, the resulting constructs were co-transfected with the packaging plasmid psPAX2 (Addgene #12260) and the envelope plasmid pMD2.G (Addgene #12259) into HEK293T cells at approximately 80% confluence using Lipofectamine LTX Reagent with PLUS Reagent. Viral supernatants were collected at 24 and 48 h after transfection and filtered through a 0.45-μm filter. A549 cells were transduced in medium containing 8 μg/mL polybrene (Sigma-Aldrich, TR-1003). Selection with 2 μg/mL puromycin dihydrochloride (MedChemExpress, HY-B1743A) was initiated 24 h after transduction and maintained for 10–12 days.

Total RNA was extracted using the FastPure Cell/Tissue Total RNA Isolation Kit V2 (Vazyme, RC112-01) and reverse-transcribed using the ProtoScript II First Strand cDNA Synthesis Kit with Random Primer Mix. Gene expression was measured by quantitative PCR (qPCR) using FastStart Universal SYBR Green Master (Roche, 04913914001) on a $qTOWER^3$ G touch real-time PCR system (Analytik Jena). Each condition was assessed in nine biological replicates ($n = 9$), and qPCR was performed in technical triplicate. After quality control and averaging across technical replicates, relative gene expression was calculated using the $2^{-\Delta\Delta Ct}$ method, with *GAPDH* as the reference gene. Groups were compared using two-sided unpaired Welch’s *t*-tests on ΔCt values.

#### Analysis of lung single-nucleus RNA-sequencing data

Lung single-nucleus RNA-sequencing datasets were obtained from a recent study (NCBI GEO: GSE310058).[32] For each sample, the mean expression of each gene was calculated separately for the inflamed state and its corresponding reference, and the difference between these means was calculated on the $\log_2(1 + \text{mean normalized expression})$ scale to obtain sample-level paired differences. Specifically, gene expression was normalized to 10,000 UMIs per nucleus, and normalized expression values were averaged across nuclei within each state. When the reference comprised multiple states, their mean expression values were given equal weighting. The absolute value of the mean sample-level paired difference was then tested against a prespecified minimum-effect threshold of 0.1 using a centered paired bootstrap-t procedure with sample-level resampling. *P* values were adjusted across all testable gene–state comparisons in the eight inflamed states using the Benjamini–Hochberg method, with FDR $< 0.05$ considered statistically significant.

#### References for Supplementary Methods

1. Cho MH, McDonald MLN, Zhou XB, et al. Risk loci for chronic obstructive pulmonary disease: a genome-wide association study and meta-analysis. *Lancet Respir Med.* 2014;2(3):214–225.
2. Chen W, Brehm JM, Manichaikul A, et al. A Genome-Wide Association Study of Chronic Obstructive Pulmonary Disease in Hispanics. *Ann Am Thorac Soc.* 2015;12(3):340–348.
3. Busch R, Hobbs BD, Zhou J, et al. Genetic Association and Risk Scores in a Chronic Obstructive Pulmonary Disease Meta-analysis of 16,707 Subjects. *Am J Respir Cell Mol Biol.* 2017;57(1):35–46.

4. Hobbs BD, de Jong K, Lamontagne M, et al. Genetic loci associated with chronic obstructive pulmonary disease overlap with loci for lung function and pulmonary fibrosis. *Nat Genet.* 2017;49(3):426–432.
5. Prokopenko D, Sakornsakolpat P, Fier HL, et al. Whole-Genome Sequencing in Severe Chronic Obstructive Pulmonary Disease. *Am J Respir Cell Mol Biol.* 2018;59(5):614–622.
6. Sakornsakolpat P, Prokopenko D, Lamontagne M, et al. Genetic landscape of chronic obstructive pulmonary disease identifies heterogeneous cell-type and phenotype associations. *Nat Genet.* 2019;51(3):494–505.
7. Ragland MF, Benway CJ, Lutz SM, et al. Genetic Advances in Chronic Obstructive Pulmonary Disease Insights from COPDGene. *Am J Respir Crit Care Med.* 2019;200(6):677–690.
8. Joo J, Hobbs BD, Cho MH, Himes BE. Trait Insights Gained by Comparing Genome-Wide Association Study Results using Different Chronic Obstructive Pulmonary Disease Definitions. *AMIA Jt Summits Transl Sci Proc.* 2020:278–287.
9. Zhao XT, Qiao D, Yang CJ, et al. Whole genome sequence analysis of pulmonary function and COPD in 19,996 multi-ethnic participants. *Nat Commun.* 2020;11(1):5182.
10. Sakaue S, Kanai M, Tanigawa Y, et al. A cross-population atlas of genetic associations for 220 human phenotypes. *Nat Genet.* 2021;53(10):1415–1424.
11. Liu CY, Ran R, Li XL, Liu GH, Xie XY, Li J. Genetic Variants Associated with Chronic Obstructive Pulmonary Disease Risk: Cumulative Epidemiological Evidence from Meta-Analyses and Genome-Wide Association Studies. *Can Respir J.* 2022;2022:3982335.
12. Zhou W, Kanai M, Wu KHH, et al. Global Biobank Meta-analysis Initiative: Powering genetic discovery across human disease. *Cell Genom.* 2022;2(10):100192.
13. Cosentino J, Behsaz B, Alipanahi B, et al. Inference of chronic obstructive pulmonary disease with deep learning on raw spirograms identifies new genetic loci and improves risk models. *Nat Genet.* 2023;55(5):787–795.
14. Shrine N, Izquierdo AG, Chen J, et al. Multi-ancestry genome-wide association analyses improve resolution of genes and pathways influencing lung function and chronic obstructive pulmonary disease risk. *Nat Genet.* 2023;55(3):410–422.
15. Lin WD, Liao WL, Chen WC, Liu TY, Chen YC, Tsai FJ. Genome-wide association study identifies novel susceptible loci and evaluation of polygenic risk score for chronic obstructive pulmonary disease in a Taiwanese population. *BMC Genomics.* 2024;25(1):607.
16. Verma A, Huffman JE, Rodriguez A, et al. Diversity and scale: Genetic architecture of 2068 traits in the VA Million Veteran Program. *Science.* 2024;385(6706):eadj1182.
17. Cerezo M, Sollis E, Ji Y, et al. The NHGRI-EBI GWAS Catalog: standards for reusability, sustainability and diversity. *Nucleic Acids Res.* 2025;53(D1):D998–D1005.
18. Chang CC, Chow CC, Tellier LCAM, Vattikuti S, Purcell SM, Lee JJ. Second-generation PLINK: rising to the challenge of larger and richer datasets. *Gigascience.* 2015;4:7.
19. Jiang MH, Anderson J, Gillespie J, Mayne M. uShuffle: A useful tool for shuffling biological sequences while preserving the k-let counts. *BMC Bioinformatics.* 2008;9:192.
20. Ritchie ME, Phipson B, Wu D, et al. limma powers differential expression analyses for RNA-sequencing and microarray studies. *Nucleic Acids Res.* 2015;43(7):e47.
21. McCarthy DJ, Smyth GK. Testing significance relative to a fold-change threshold is a TREAT. *Bioinformatics.* 2009;25(6):765–771.
22. Phipson B, Lee S, Majewski IJ, Alexander WS, Smyth GK. Robust Hyperparameter

Estimation Protects against Hypervariable Genes and Improves Power to Detect Differential Expression. *Ann Appl Stat.* 2016;10(2):946–963.

23. Coetzee SG, Hazelett DJ. motifbreakR v2: expanded variant analysis including indels and integrated evidence from transcription factor binding databases. *Bioinform Adv.* 2024;4(1):vbae162.
24. Vorontsov IE, Eliseeva IA, Zinkevich A, et al. HOCOMOCO in 2024: a rebuild of the curated collection of binding models for human and mouse transcription factors. *Nucleic Acids Res.* 2024;52(D1):D154–163.
25. Taher L, Smith RP, Kim MJ, Ahituv N, Ovcharenko I. Sequence signatures extracted from proximal promoters can be used to predict distal enhancers. *Genome Biol.* 2013;14(10):R117.
26. Kanehisa M, Furumichi M, Sato Y, Matsuura Y, Ishiguro-Watanabe M. KEGG: biological systems database as a model of the real world. *Nucleic Acids Res.* 2025;53(D1):D672–677.
27. Ragueneau E, Gong CQ, Sinquin P, et al. The Reactome Knowledgebase 2026. *Nucleic Acids Res.* 2026;54(D1):D673–681.
28. Alexander SPH, Cidlowski JA, Gibb AJ, et al. The Concise Guide to PHARMACOLOGY 2025/26: Nuclear hormone receptors. *Br J Pharmacol.* 2025;182:S242–258.
29. Aguet F, Barbeira AN, Bonazzola R, et al. The GTEx Consortium atlas of genetic regulatory effects across human tissues. *Science.* 2020;369(6509):1318–1330.
30. Oliva M, Demanelis K, Lu YH, et al. DNA methylation QTL mapping across diverse human tissues provides molecular links between genetic variation and complex traits. *Nat Genet.* 2023;55(1):112–122.
31. Nasser J, Bergman DT, Fulco CP, et al. Genome-wide enhancer maps link risk variants to disease genes. *Nature.* 2021;593(7858):238–243.
32. Zhang YN, Wei HH, Nouws J, et al. Aberrant cellular communities underlying disease heterogeneity in chronic obstructive pulmonary disease. *Nat Genet.* 2026;58(2):376–391.

### Supplementary Figures S1 to S6

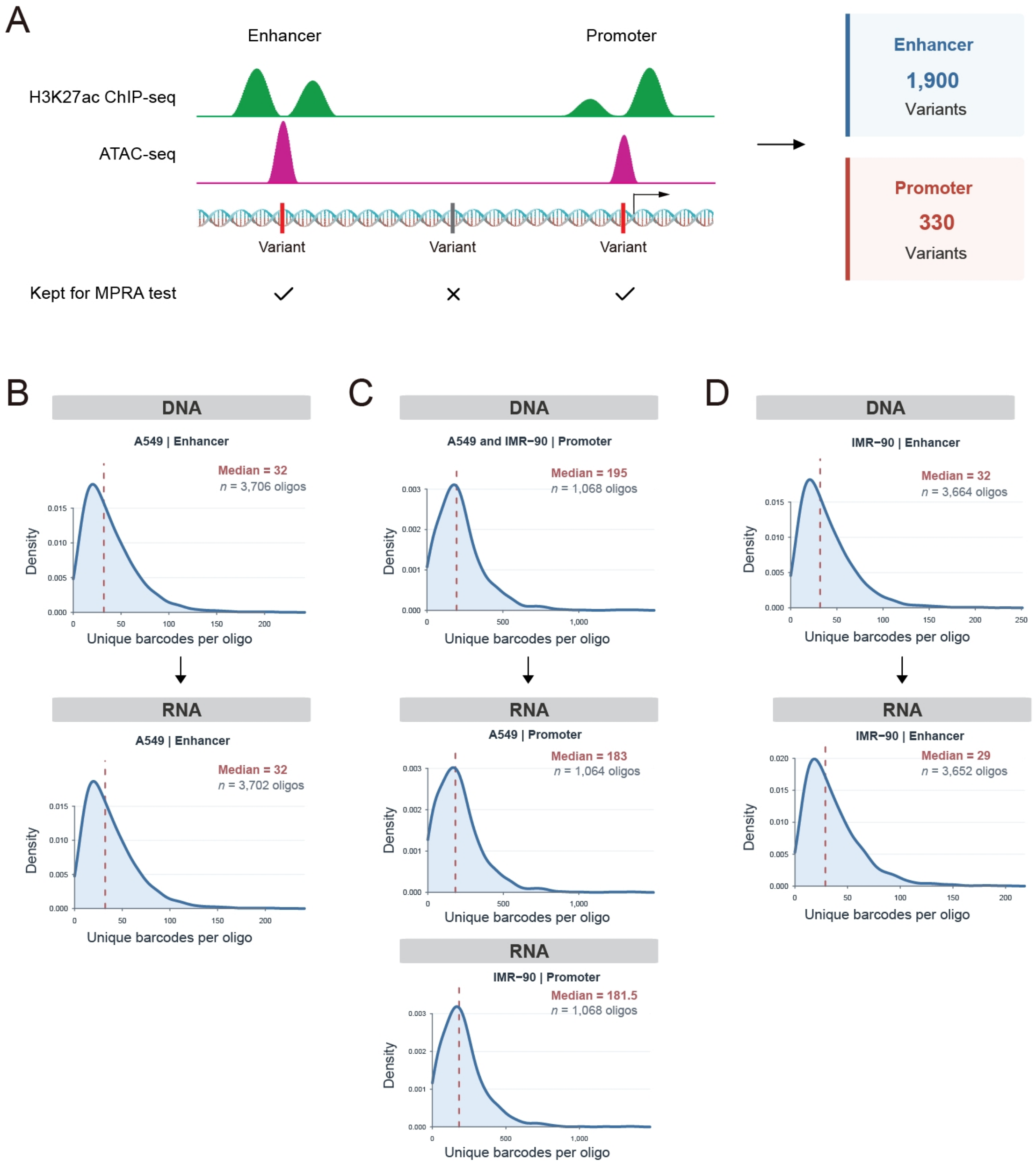

**Figure S1. Candidate variant selection strategy and unique barcode counts for each tested sequence**

**A** Schematic illustrating the candidate variant selection strategy. After separately merging ATAC-seq and H3K27ac ChIP-seq peaks across lung tissues and cell lines, we retained variants that overlapped both merged peak sets, yielding 1,900 candidate enhancer variants and 330 candidate promoter variants. **B–D** Distributions of unique barcode counts per oligo for A549 enhancer (**B**), A549/IMR-90 promoter (**C**), and IMR-90 enhancer (**D**) MPRA libraries, respectively. Distributions for plasmid DNA libraries are shown in the upper panels, whereas those for cDNA libraries are shown in the lower panels. A549 and IMR-90 cells were transfected with the same promoter plasmid DNA library; therefore, its barcode distribution is shown only once.

Dashed lines indicate the median values.

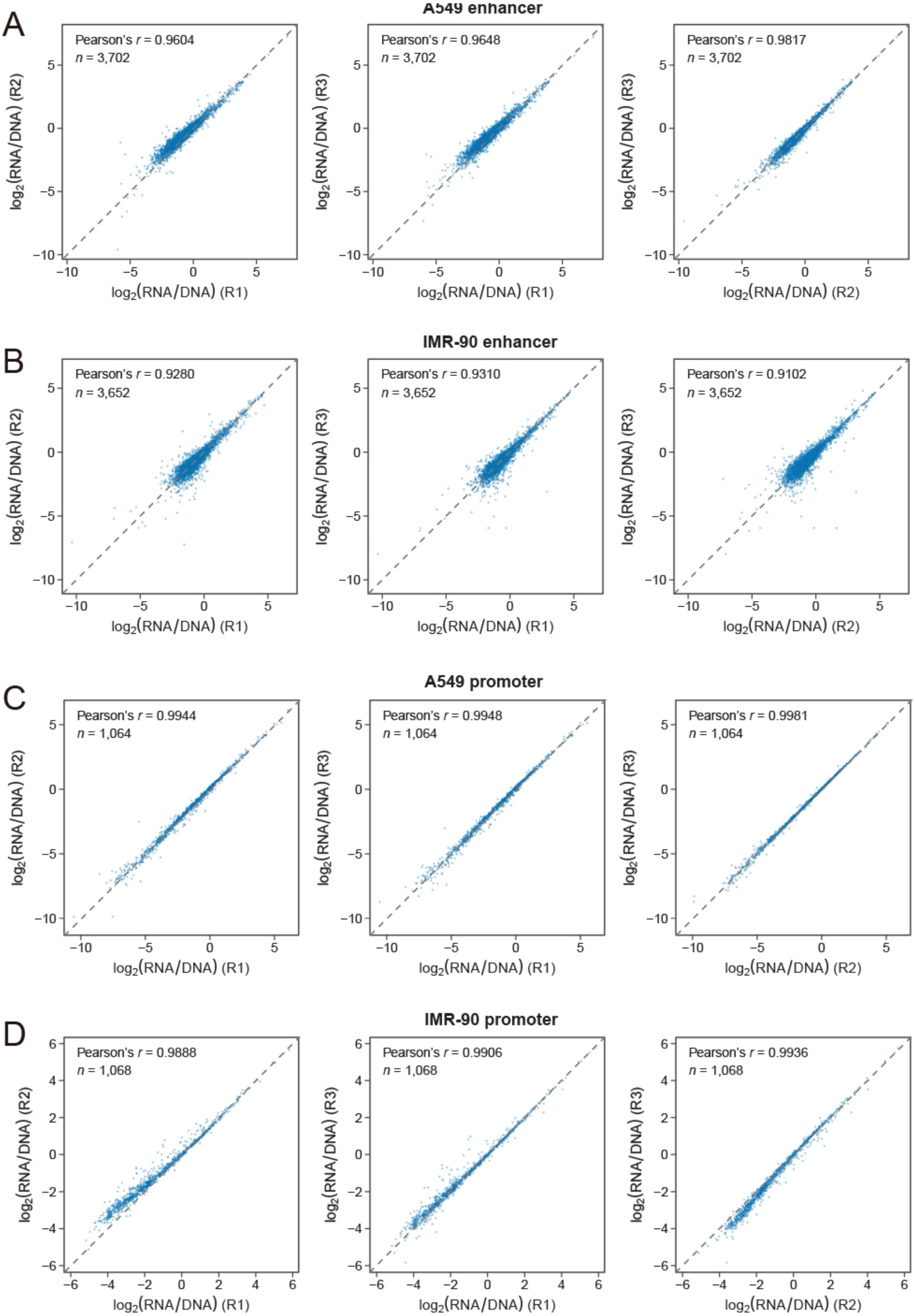

#### Figure S2. Reproducibility of MPRA activity measurements for enhancers and promoters across biological replicates

Pairwise correlations of MPRA activity measurements, expressed as $\log_2(\text{RNA/DNA})$, among three biological replicates for A549 enhancer (**A**), IMR-90 enhancer (**B**), A549 promoter (**C**), and IMR-90 promoter (**D**) assays. Points represent individual tested sequences. Pearson’s correlation coefficients ($r$) and numbers of oligos ($n$) are shown. Dashed lines indicate $y = x$.

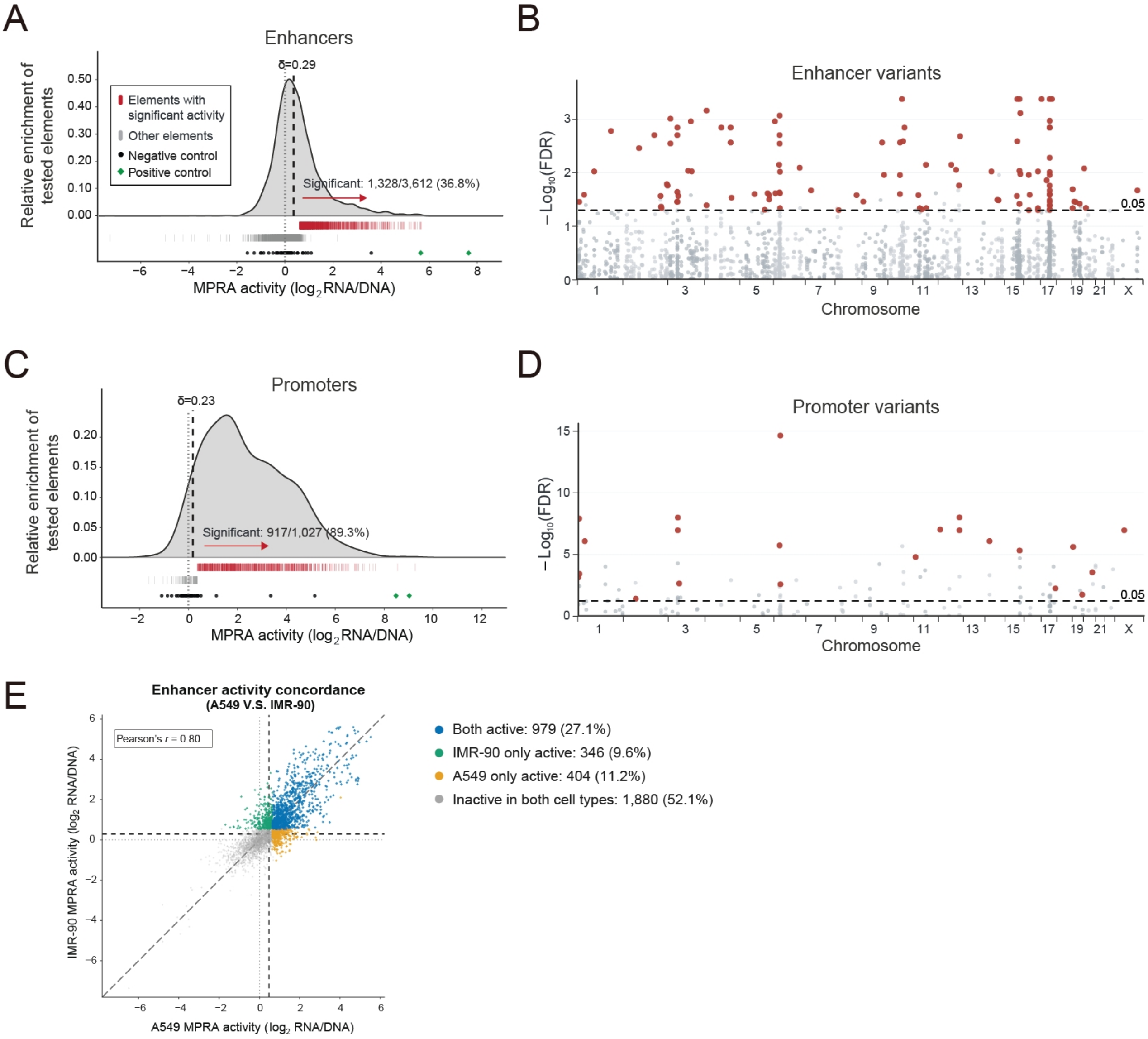

#### Figure S3. MPRA activity and allelic effects in IMR-90 cells and enhancer activity concordance between cell types

**A, C** Distributions of mean MPRA activity ($log_2$(RNA/DNA)) for each candidate enhancer (**A**) or promoter (**C**) sequence in IMR-90 cells. MPRA activity values were adjusted by subtracting the median activity of negative controls within each biological replicate. Red rugs indicate significantly active elements, whereas gray rugs indicate elements that did not meet the significance criteria. Black dots and green diamonds denote negative and positive controls, respectively. Dotted vertical lines indicate the median MPRA activity of the negative controls, and bold dashed vertical lines indicate the minimum activity thresholds, each defined as the median absolute deviation (MAD) of the negative-control activities ($\delta = 0.29$ for enhancer and 0.23 for promoter). **B, D** Manhattan plots showing MPRA significance for REF–ALT pairs in enhancers (**B**) and promoters of protein-coding genes (**D**) in IMR-90 cells. Red points denote MPRA-significant pairs, whereas gray points indicate pairs that did not meet the significance criteria. Horizontal dashed lines indicate the threshold (FDR = 0.05). **E** Correlation of enhancer activity between A549 and IMR-90 cells. Each point represents an individual tested sequence. Colors indicate sequences classified as significantly active in both cell types (blue), only in A549 cells (orange), only in IMR-90 cells (green), or not significantly active in either cell type (gray).

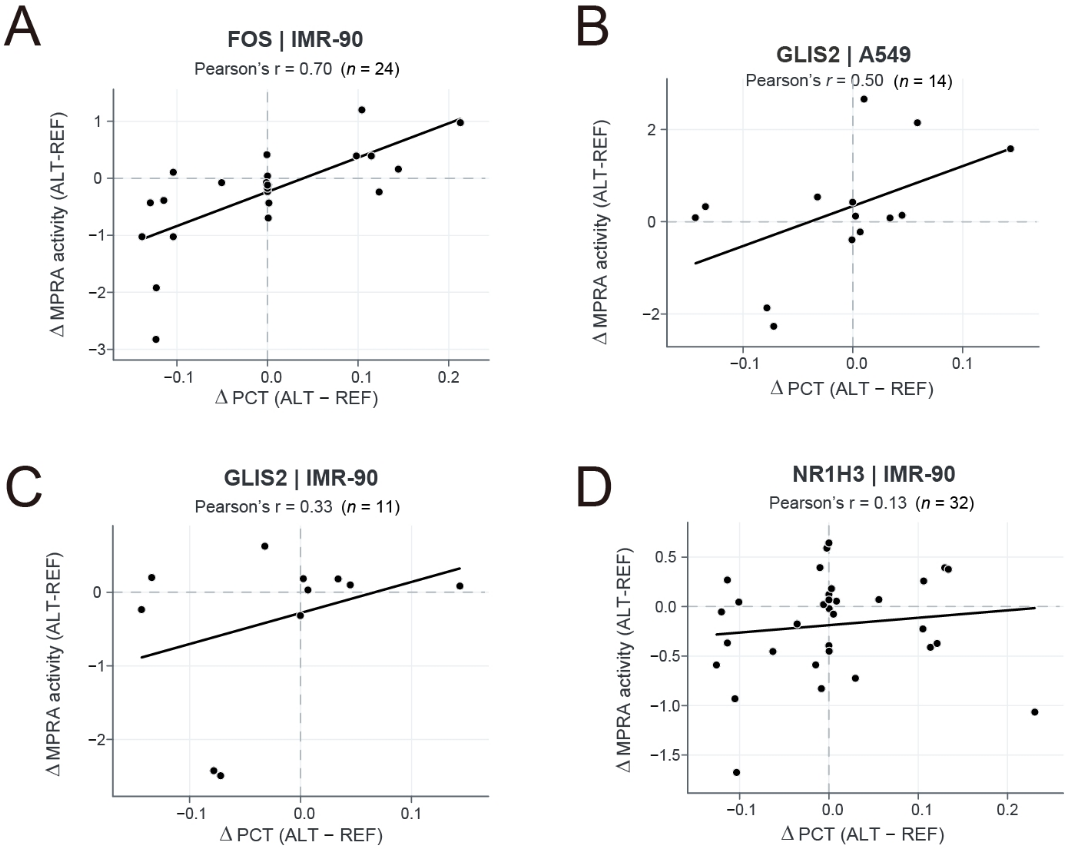

**Figure S4. Correlations between TF motif score changes and allelic enhancer MPRA effects**

Pearson correlations between changes in normalized TF motif binding scores (ΔPCT; ALT − REF) and changes in MPRA activity (ALT − REF), shown for FOS in IMR-90 cells (**A**), GLIS2 in A549 cells (**B**), and GLIS2 (**C**) and NR1H3 (**D**) in IMR-90 cells. Solid lines indicate linear regression fits.

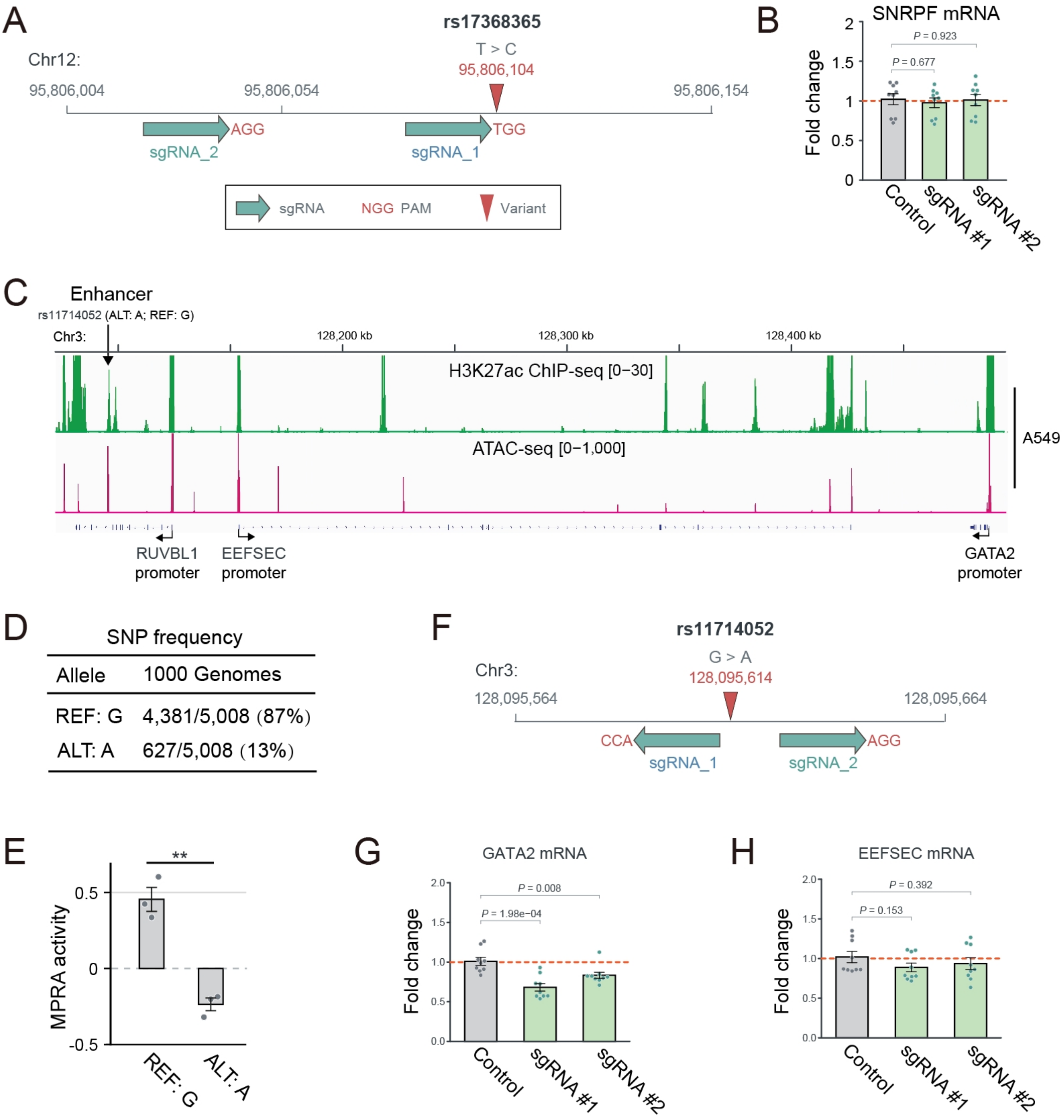

SNP frequency

| Allele | 1000 Genomes |
| --- | --- |
| REF: G | 4,381/5,008 (87%) |
| ALT: A | 627/5,008 (13%) |

#### Figure S5. CRISPRi targeting of the rs17368365 and rs11714052 regions in A549 cells

**A** Schematic illustration of sgRNA target sites around rs17368365. **B** RT–qPCR analysis of *SNRPF* expression following CRISPRi targeting of the rs17368365-containing enhancer. **C** ATAC-seq and H3K27ac ChIP-seq signals at the rs11714052-containing enhancer and the *EEFSEC* and *GATA2* promoters in A549 cells. The downward arrow indicates the variant position. **D** Allele frequencies of rs11714052 in the 1000 Genomes Project. **E** MPRA activities of the REF (G) and ALT (A) alleles of rs11714052 in A549 cells, expressed as $\log_2$(RNA/DNA). Bars show mean ± SEM. ** Benjamini–Hochberg-adjusted $P < 0.01$ (limma empirical Bayes–moderated *t*-test). **F** Schematic illustration of sgRNA target sites around rs11714052. **G, H** RT–qPCR measurement of *GATA2* (**G**) and *EEFSEC* (**H**) expression following CRISPRi targeting of the rs11714052-containing enhancer. In **B**, **G**, and **H**, each point represents one biological replicate, with gene expression normalized to GAPDH. An sgRNA targeting the AAVS1 locus was used as a control ($n = 9$). RT–qPCR *P* values were obtained using two-sided unpaired Welch’s *t*-tests based on ΔCt values. Bars show mean ± SEM. PAM, protospacer-adjacent motif.

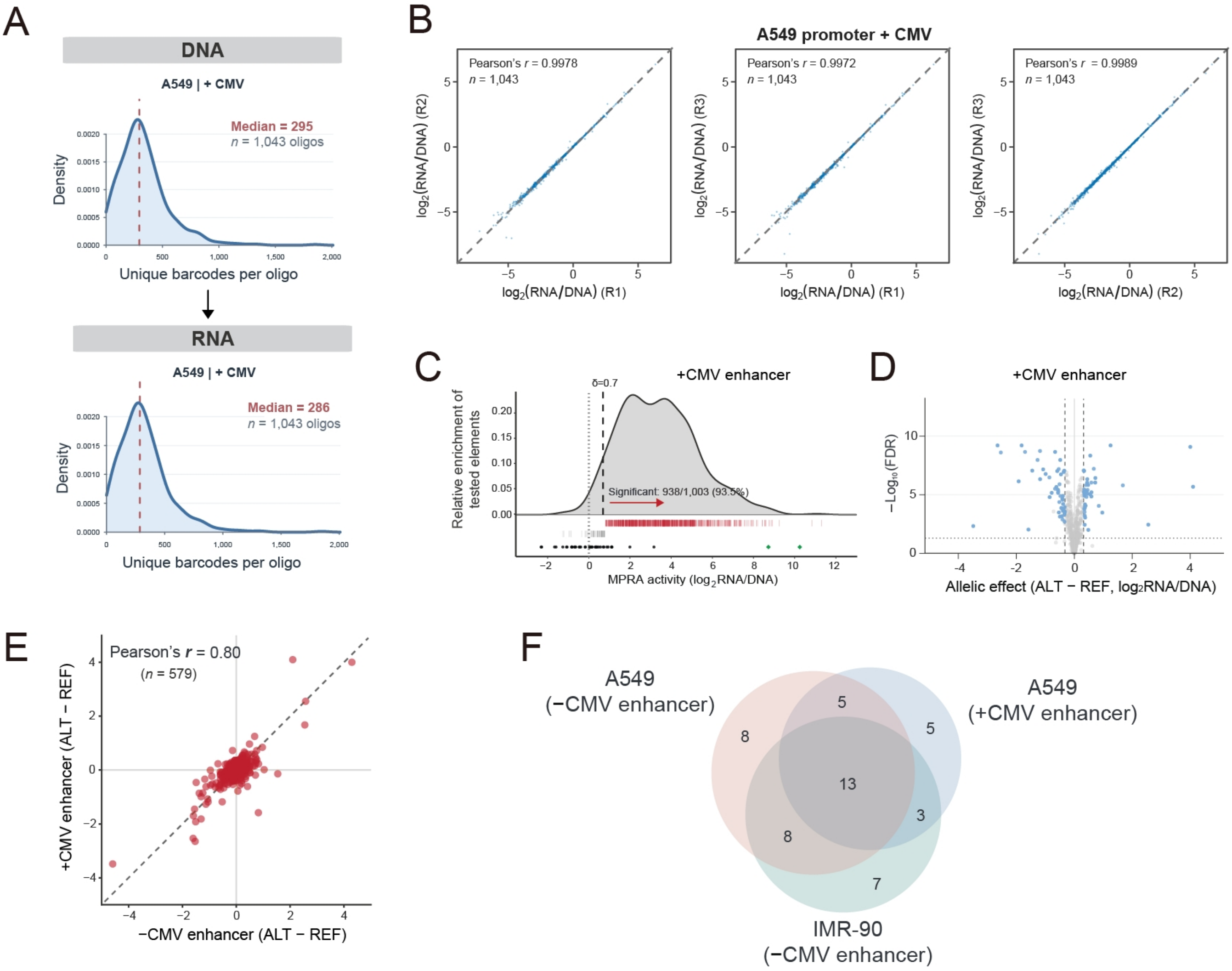

**Figure S6. Characterization of a promoter MPRA experiment incorporating a CMV enhancer**

**A** Distributions of unique barcode counts per oligo in the A549 promoter MPRA experiment with a CMV enhancer. Plasmid DNA and cDNA library distributions are shown in the upper and lower panels, respectively. Dashed lines indicate the medians. **B** Pairwise correlations of promoter MPRA activities among three biological replicates. **C** Distribution of mean MPRA activity for each candidate promoter sequence in A549 cells. MPRA activity values were adjusted by subtracting the median activity of negative controls within each biological replicate. Red rugs indicate significantly active elements, whereas gray rugs indicate elements that did not meet the significance criteria. Black dots and green diamonds denote negative and positive controls, respectively. The dotted vertical line indicates the median MPRA activity of the negative controls, and the bold dashed vertical line marks the minimum activity threshold, defined as the median absolute deviation (MAD) of the negative-control activities ($\delta = 0.70$). **D** Volcano plot of allelic MPRA effects in the A549 promoter MPRA experiment with a CMV enhancer. Each point represents a REF–ALT pair; blue points denote MPRA-significant pairs, and gray points indicate other tested pairs. Vertical dashed lines mark $\pm\log_2(1.25)$, and the horizontal dotted line marks

FDR = 0.05. **E** Correlation of promoter allelic MPRA effects (ALT − REF) between A549 assays without and with a CMV enhancer. Each point represents a matched REF–ALT pair tested in both conditions. **F** Venn diagram showing the overlap of non-protein-coding genes associated with MPRA-significant promoter variants across three conditions: A549 without a CMV enhancer, A549 with a CMV enhancer, and IMR-90 without a CMV enhancer.

### Supplementary Tables S1, S2 and S9

#### Supplementary Table S1. Sequences of oligonucleotides used in the study

| ID | Oligonucleotide sequence (5'–3') |
| --- | --- |
| Sequences of oligonucleotides used for MPRA (barcode incorporation): | |
| MPRA_barcode_enhancer_F | AGATTGATCTAGAGCATGCACCGGTNNNNNNNNNNNNNNNNACAAGTTCAGCGTGTCCG |
| MPRA_barcode_enhancer_R | CGAAGCGGCCGGCCGAATTCGTCGACGCTCCTGGACGTAGCCTTC |
| MPRA_barcode_promoter_F | TTTCTCTGGCCTAACTGGCCGGTACCAAGATGGAACCGCTGGAG |
| MPRA_barcode_promoter_R | GCCCAGTGCCTCACGACCGGGCCCNNNNNNNNNNNNNNNNTGACGAACGTGCCGGGAGGTAGATGAGATG |
| Sequences of oligonucleotides used for MPRA (molecular cloning): | |
| MPRA_cloning_1_F | TAGATTGATCTAGAGCATGCACCGGTCCTGGGGCACAAGCTGGAGTACAACTACAA |
| MPRA_cloning_1_R | CGAAGCGGCCGGCCGAATTCGTCGACGTGGCTGTTGTAGTTGTACTCCAGCTTGTG |
| MPRA_cloning_2_F | TAGATTGATCTAGAGCATGCACCGGTGACAGCAGAGATCCAGTTTATCG |
| MPRA_cloning_2_R | CGAAGCGGCCGGCCGAATTCGTCGACTCATGGTAATAGCGATGACTAATACG |
| Sequences of oligonucleotides used for MPRA (plasmid DNA sequencing): | |
| MPRA_DNA_enhancer_F | AATGATACGGCGACCACCGAGATCTACACGACCTGTAACACTCTTTCCCTACACGACGCTCTTCCGATCTGGAGTTGTCCCAATTCTTG |
| MPRA_DNA_enhancer_R | CAAGCAGAAGACGGCATACGAGATCGTGTAGGGTGACTGGAGTTCAGACGTGTGCTCTTCCGATCTTATCATGTCTGCTCGAAGC |
| MPRA_DNA_promoter_F | AATGATACGGCGACCACCGAGATCTACACATGTAACTACACTCTTTCCCTACACGACGCTCTTCCGATCTCAAGATGGAACCGCTGGAG |
| MPRA_DNA_promoter_R | CAAGCAGAAGACGGCATACGAGATGTAGTGTCGTGACTGGAGTTCAGACGTGTGCTCTTCCGATCTAACCTTGATACTTACCTGCCCA |
| Sequences of oligonucleotides used for MPRA (reverse transcription): | |
| MPRA_RT_primer | CAAACTCATCAATGTATCTTATCATG |
| Sequences of oligonucleotides used for MPRA (cDNA sequencing): | |
| MPRA_cDNA_enhancer_1_F | TCGTGAGGCACTGGGCAG*G*T*G*T*C |
| MPRA_cDNA_enhancer_1_R | CTTATCATGTCTGCTCGAAGC |
| MPRA_cDNA_enhancer_2_F | AATGATACGGCGACCACCGAGATCTACACGACCTGTAACACTCTTTCCCTACACGACGCTCTTCCGATCTGGAGTTGTCCCAATTCTTG |
| MPRA_cDNA_enhancer_2_R | CAAGCAGAAGACGGCATACGAGATCGTGTAGGGTGACTGGAGTTCAGACGTGTGCTCTTCCGATCTTATCATGTCTGCTCGAAGC |
| MPRA_cDNA_promoter_F | AATGATACGGCGACCACCGAGATCTACACGTTTCAGAACACTCTTTCCCTACACGACGCTCTTCCGATCTACCTCCCGGCACGTTCGTC |
| MPRA_cDNA_promoter_R | CAAGCAGAAGACGGCATACGAGATTGTATGCAGTGACTGGAGTTCAGACGTGTGCTCTTCCGATCTGCAGGGTGGACACCT*G*C*C*C*A |

| | |
| --- | --- |
| Sequences of oligonucleotides used for CRISPRi: | |
| CRISPRi_1_gRNA_1_F | CACCGTGATCTCACTGTAACAGCA |
| CRISPRi_1_gRNA_1_R | AAACTGCTGTTACAGTGAGATCAC |
| CRISPRi_1_gRNA_2_F | CACCGACAATATTGGTGACACATC |
| CRISPRi_1_gRNA_2_R | AAACGATGTGTCACCAATATTGTC |
| CRISPRi_2_gRNA_1_F | CACCGATGCGTGATTCAAGTCCATG |
| CRISPRi_2_gRNA_1_R | AAACCATGGACTTGAATCACGCATC |
| CRISPRi_2_gRNA_2_F | CACCGCAAGTGAAAGAAACCGCCTG |
| CRISPRi_2_gRNA_2_R | AAACCAGGCGGTTTCTTTCACTTGC |
| CRISPRi_AAVS1-gRNA_F | CACCGTCCCCTCCACCCCACAGTG |
| CRISPRi_AAVS1-gRNA_R | AAACCACTGTGGGGTGGAGGGGAC |
| Sequences of oligonucleotides used for gene expression (RT-qPCR): | |
| GAPDH_F | GGAGCGAGATCCCTCCAAAAT |
| GAPDH_R | GGCTGTTGTCATACTTCTCATGG |
| NTN4_F | TGTTGTCAAGAAGGGCGCTA |
| NTN4_R | ACGCGAAGGTTGGTGATCTT |
| SNRPF_F | AGAGTAGCCTGCAACATTCG |
| SNRPF_R | GATAGCCCTTGTACTCCATTCC |
| EEFSEC_F | GGAGTTTGAGAAGCCCGTCA |
| EEFSEC_R | CTGTCGGCGTAGTTCCTGTC |
| GATA2_F | AAGGCTCGTTCCTGTTCAGA |
| GATA2_R | AGTCTTCGCTTGGGCTTGAT |

*Phosphorothioate

### Supplementary Table S2. ATAC-seq and H3K27ac datasets used to define candidate lung enhancers and promoters

| | Assay | Biosample | ENCODE experiment accession | ENCODE analysis accession | ENCODE pipeline version | ENCODE dataset link |
| --- | --- | --- | --- | --- | --- | --- |
| **ATAC-seq (11 experiments)** | | | | | | |
| 1 | ATAC-seq | Lung tissue | ENCSR647AOY | ENCAN079QLM | ENCODE4 v1.9.1 | https://www.encodeproject.org/ENCSR647AOY/ |
| 2 | ATAC-seq | Left lung tissue | ENCSR682ETE | ENCAN549RGF | ENCODE4 v1.9.1 | https://www.encodeproject.org/ENCSR682ETE/ |
| 3 | ATAC-seq | Upper lobe of left lung tissue | ENCSR242QRV | ENCAN747ETK | ENCODE4 v1.9.1 | https://www.encodeproject.org/ENCSR242QRV/ |
| 4 | ATAC-seq | Upper lobe of left lung tissue | ENCSR895SEG | ENCAN251ASB | ENCODE4 v1.9.1 | https://www.encodeproject.org/ENCSR895SEG/ |
| 5 | ATAC-seq | Lower lobe of left lung tissue | ENCSR555ZDH | ENCAN901YXV | ENCODE4 v1.9.1 | https://www.encodeproject.org/ENCSR555ZDH/ |
| 6 | ATAC-seq | Upper lobe of right lung tissue | ENCSR990NNX | ENCAN129GXH | ENCODE4 v1.9.1 | https://www.encodeproject.org/ENCSR990NNX/ |
| 7 | ATAC-seq | Lower lobe of right lung tissue | ENCSR923VTG | ENCAN008ZRY | ENCODE4 v1.9.1 | https://www.encodeproject.org/ENCSR923VTG/ |
| 8 | ATAC-seq | Lower lobe of right lung tissue | ENCSR948MQC | ENCAN887UPQ | ENCODE4 v1.9.1 | https://www.encodeproject.org/ENCSR948MQC/ |
| 9 | ATAC-seq | A549 cell line | ENCSR032RGS | ENCAN065GGH | ENCODE4 v1.9.1 | https://www.encodeproject.org/ENCSR032RGS/ |
| 10 | ATAC-seq | IMR-90 cell line | ENCSR200OML | ENCAN754KOE | ENCODE4 v1.9.1 | https://www.encodeproject.org/ENCSR200OML/ |
| 11 | ATAC-seq | A549 cell line | ENCSR220ASC | ENCAN510JWR | ENCODE4 v1.8.0 | https://www.encodeproject.org/ENCSR220ASC/ |
| **H3K27ac ChIP-seq (15 experiments)** | | | | | | |
| 1 | H3K27ac ChIP-seq | Lung tissue | ENCSR550WUX | ENCAN292IUV | ENCODE4 v1.5.1 | https://www.encodeproject.org/ENCSR550WUX/ |
| 2 | H3K27ac ChIP-seq | Lung tissue | ENCSR540ADS | ENCAN662MLX | ENCODE4 v1.5.1 | https://www.encodeproject.org/ENCSR540ADS/ |
| 3 | H3K27ac ChIP-seq | Left lung tissue | ENCSR510RPC | ENCAN158TRQ | ENCODE4 v1.8.0 | https://www.encodeproject.org/ENCSR510RPC/ |
| 4 | H3K27ac ChIP-seq | Left lung tissue | ENCSR494WCX | ENCAN308MWZ | ENCODE4 v1.5.0 | https://www.encodeproject.org/ENCSR494WCX/ |
| 5 | H3K27ac ChIP-seq | Upper lobe of left lung tissue | ENCSR453MUW | ENCAN525KML | ENCODE4 v1.5.1 | https://www.encodeproject.org/ENCSR453MUW/ |
| 6 | H3K27ac ChIP-seq | Upper lobe of left lung tissue | ENCSR948TOS | ENCAN907KZQ | ENCODE4 v1.5.1 | https://www.encodeproject.org/ENCSR948TOS/ |
| 7 | H3K27ac ChIP-seq | Upper lobe of left lung tissue | ENCSR505YFA | ENCAN910OYS | ENCODE4 v1.5.1 | https://www.encodeproject.org/ENCSR505YFA/ |

| | | | | | | |
|---|---|---|---|---|---|---|
| 8 | H3K27ac ChIP-seq | Upper lobe of left lung tissue | ENCSR738SXD | ENCAN910LUR | ENCODE4 v1.5.1 | https://www.encodeproject.org/ENCSR738SXD/ |
| 9 | H3K27ac ChIP-seq | Lower lobe of left lung tissue | ENCSR313CEH | ENCAN841AMS | ENCODE4 v1.5.0 | https://www.encodeproject.org/ENCSR313CEH/ |
| 10 | H3K27ac ChIP-seq | Lower lobe of left lung tissue | ENCSR875OQJ | ENCAN299DGS | ENCODE4 v1.5.0 | https://www.encodeproject.org/ENCSR875OQJ/ |
| 11 | H3K27ac ChIP-seq | Upper lobe of right lung tissue | ENCSR954JMZ | ENCAN259GCP | ENCODE4 v1.8.0 | https://www.encodeproject.org/ENCSR954JMZ/ |
| 12 | H3K27ac ChIP-seq | Lower lobe of right lung tissue | ENCSR837DVF | ENCAN612EAR | ENCODE4 v1.8.0 | https://www.encodeproject.org/ENCSR837DVF/ |
| 13 | H3K27ac ChIP-seq | A549 cell line | ENCSR778NQS | ENCAN651RIH | ENCODE4 v1.5.1 | https://www.encodeproject.org/ENCSR778NQS/ |
| 14 | H3K27ac ChIP-seq | A549 cell line | ENCSR783SNV | ENCAN182FWK | ENCODE4 v1.5.1 | https://www.encodeproject.org/ENCSR783SNV/ |
| 15 | H3K27ac ChIP-seq | IMR-90 cell line | ENCSR002YRE | ENCAN347PDL | ENCODE4 v1.5.1 | https://www.encodeproject.org/ENCSR002YRE/ |

### Supplementary Table S9. Non-protein-coding genes linked to MPRA-significant promoter variants

| *Gene* | Significant promoter variants |
| --- | --- |
| *CYP2T1P* | rs185308415 |
| *DLEU2* | rs41284816 |
| *DM1-AS* | chr19:45770204:<br>CCAGCAGCAGCAGCAGCAGCAGCAGCAGCAGCAGCAGCAGCAG<br>CAG:C |
| ENSG00000230698 | rs2280406 |
| ENSG00000242531 | rs73188396 |
| ENSG00000243797 | rs35267491 |
| ENSG00000250385 | rs10475282 |
| ENSG00000262539 | rs71138538; rs112266850; rs865780661 |
| ENSG00000267141 | rs4806814 |
| ENSG00000267198 | rs1879586 |
| ENSG00000271581 | rs41563615 |
| ENSG00000275559 | rs41284816 |
| ENSG00000279446 | rs13154281 |
| ENSG00000285907 | rs3138493 |
| ENSG00000289729 | rs578102530; rs541891089; rs759690282; rs2696499 |
| ENSG00000290074 | rs3738484 |
| ENSG00000291008 | rs35902873 |
| ENSG00000291018 | rs2458213; rs374689188; rs113613291; rs112535292; rs113182122; rs112775718; rs112534607; rs112464485 |
| ENSG00000291046 | rs2038982; rs4638420 |
| ENSG00000294546 | rs2273101 |
| ENSG00000294852 | rs12916833 |
| ENSG00000296082 | rs9468831 |
| ENSG00000300094 | rs10667251 |
| ENSG00000303029 | rs2647024 |
| ENSG00000304527 | rs2185724 |

| | |
|---|---|
| ENSG00000305169 | rs74652075; rs2668719; rs2732652 |
| ENSG00000306015 | rs4468203 |
| ENSG00000307923 | rs28986194 |
| ENSG00000309733 | rs9271564; rs9271571; rs9271586; rs9271587; rs9271591 |
| ENSG00000310084 | rs17209747 |
| *GBA1LP* | rs2974929 |
| *HAGLR* | rs2072588 |
| *HCG4* | rs1610719 |
| *HLA-DRB9* | rs28986194 |
| *HLA-F-AS1* | rs60681449 |
| *HLA-V* | rs1610641; rs1611204; rs1610718 |
| *KANSL1-AS1* | rs544935655; rs113417378; rs111923769; rs187270294 |
| *LINC02288* | rs10873301 |
| *MAPKAPK5-AS1* | rs151283114 |
| *MAPT-AS1* | rs111972148 |
| *MAPT-IT1* | rs111972148 |
| *MIPEPP3* | rs4638420 |
| *PARD6BP1* | rs56261418 |
| *PPIEL* | rs35435329 |
| *PPM1B-DT* | rs2034695 |
| *ROCR* | rs75558990 |
| *SYNPO2L-AS1* | rs3812629 |
| *TGFB2-AS1* | rs112369231; rs10482719 |
| *TSHZ3-AS1* | rs769813617 |
